# DOT1L couples chromatin accessibility to transcription factor networks that specify neuronal identity in the developing hippocampus and cortex

**DOI:** 10.64898/2026.12.02.770763

**Authors:** Johan Rollin, Camila L. Fullio, Arquimedes Cheffer, Baraa Shawahna, Maira Mirza, Annalisa Izzo, Maren Hackenberg, Sonia Maria Krißmer, Harald Binder, Thomas Manke, Tanja Vogel

## Abstract

How progenitors of the dorsal telencephalon give rise to the distinct neuronal classes of the hippocampus remains poorly understood. Here we show that the histone methyltransferase DOT1L couples chromatin accessibility to transcription factor activity to control this process. Using single-cell multiome, spatial transcriptomic and chromatin accessibility profiling of control and *Dot1l*-deficient mouse forebrains from E16.5 to P0, we find that hippocampal and cortical progenitors share most of their transcriptional programmes and diverge notably as cells commit to neuronal fates. DOT1L sustains accessibility at SOX-bound regulatory elements and thereby maintains *Tcf4*, *Zbtb20* and *Lhx2* expression, while limiting *Bcl11b* and *Sox5*, which repress one another through DOT1L-sensitive sites. Loss of DOT1L releases this constraint, expands subiculum identity and depletes CA3 and dentate neurons. Trajectory inference and in silico perturbation further suggest that *Bcl11b*-expressing subicular cells contribute to CA field identity. DOT1L thus synchronises chromatin and transcriptional dynamics to set neuronal identity in adjacent, but distinct forebrain regions.

- DOT1L couples chromatin accessibility to TF networks in the developing forebrain
- DOT1L sustains *Tcf4*, *Zbtb20* and *Lhx2* expression via SOX-bound accessible elements
- *Bcl11b* and *Sox5* repress each other through DOT1L-sensitive regulatory sites
- DOT1L loss expands subiculum identity at the expense of CA3 and dentate neurons

## Introduction

The hippocampus arises from the medial pallium of the dorsal telencephalon [1]. Its neuronal circuits underlie learning, memory and emotional processing [2], and its three-layered architecture is highly conserved across vertebrates [3]. Despite this functional prominence, the developmental origins of hippocampal neuronal classes remain incompletely resolved, and cortical and hippocampal progenitors have not been compared systematically. The two populations are direct neighbours in the dorsal telencephalon and share radial organisation and migratory programmes, yet they generate a three– and a six-layered neuronal output, respectively. Whether this divergence reflects distinct transcriptional programmes in progenitors, a difference in their temporal sequence, or the differential interpretation of shared programmes at the chromatin level remains unresolved.

The mature hippocampus is structured by the *cornu ammonis* (CA) fields and the dentate gyrus (DG). The development of both regions starts during embryogenesis, but continues to a large extent during postnatal stages [4–6]. Whereas the developmental origin is comparably better studied for the DG, CA origin and field specification is less clear. In current understanding, CA and DG neurons originate from apical progenitors (AP) [4,7] that localise within the ventricular zone (VZ) for CA fields, and to a specialised VZ, the dentate neuroepithelium, for the DG [8]. Both AP populations generate glutamatergic pyramidal and granule cells. According to this spatial organisation, the CA neuroepithelium defines a distinct progenitor domain compared to the DG [4,9], and is as such framed by the cortical/subicular and the dentate neuroepithelium. Nonetheless, a recent study suggests heterogeneity in the CA fields origin itself. Clonal cell analyses of E9.5 hippocampal progenitors suggests that CA1 and CA3 neurons could derive from different stem cells pools [10], in spite of a common CA neuroepithelium. Following APs, committed hippocampal intermediate progenitors (IPCs) and differentiating neurons emerge during embryonic development, all of which migrate along the radial and longitudinal axes in the CA fields [11,12] and DG [8]. In this regard, the hippocampus progenitors follow a similar developmental trajectory as those residing in the cerebral cortex [13].

Much of our current understanding about hippocampus and cortical development relies on studies reporting transcription factors (TFs) loss-of-function (LOF), and they give valuable insights into how the developmental processes are controlled by gene expression. However, studies of hippocampus development seem to resolve incompletely the transcriptional programs underlying diverging spatio-temporal cell fate trajectories of cortical/subicular, CA and DG progenitors. For example, earlier studies rely on broadly expressed AP and IPC markers, including *Pax6*, *Sox9*, *Eomes* or *Notch* signalling pathway members [8], all of which regulate cortical and hippocampus development. Conceptually, one might expect either a distinct set of TFs defining the CA and/or DG neuroepithelium, and/or different chromatin landscapes that mediate different gene activities through presence or absence of TFs at distinct cortical or hippocampal regulative sites. In this sense, upstream signals coordinating the expression of instructing TFs, and preparing the accessibility of TF binding sites on the chromatin concomitantly, still await identification. Epigenetic mechanisms converge on both processes, i.e. they regulate gene expression and chromatin accessibility. Accordingly, they act exactly in such a concerted manner, that is necessary to orchestrate and dovetail the diverse transcriptional processes during development. But especially during embryonic hippocampus development, the epigenetic regulative layer is, as of yet, only explored rudimentarily. Few examples of epigenetic modifiers have been studied in LOF settings [14,15], but mechanistic resolution is missing in these studies.

We used a LOF paradigm of the histone methyltransferase *disruptor-of-telomeric-silencing-1-like,* DOT1L, to showcase epigenetic regulation as an essential determinant of embryonic hippocampus development. DOT1L conditional knock-out mouse mutants (KO) present a disrupted cytoarchitecture of the hippocampus, with a striking reduction of the DG [16]. In various parts of the central nervous system (CNS), including the cerebral cortex, DOT1L impacts development [16–18], whereby DOT1L deficiency generally accelerates neuronal differentiation and migration. Thus, alterations in the hippocampus in DOT1L-KO suggested that studying DOT1L loss with a high resolution provides a deeper understanding of general principles of embryonic hippocampus in comparison to cortical development.

Here we show that DOT1L acts as an upstream regulator of transcription factors that balance progenitor proliferation, differentiation and maturation in the hippocampus. Combining single-cell transcriptome sequencing (scRNA-seq), spatial transcriptomics and single-cell assay for transposase-accessible chromatin sequencing (scATAC-seq) of control and mutant hippocampus, we resolved the differentiation paths towards CA and DG fates from E16.5 to P0 and related transcription factor expression to target accessibility at the chromatin level. DOT1L limits differentiation of precursors and maturation of committed neurons by coordinating transcription and chromatin accessibility of key transcription factors in both hippocampus and cortex, and its loss reorganises the underlying gene regulatory networks. Mechanistically, DOT1L shapes the epigenetic landscape interpreted by SOX2, sustaining *Tcf4*, *Zbtb20* and *Lhx2* expression, while restricting *Bcl11b* and *Sox5*, which repress one another through DOT1L-sensitive regulatory sites. Integrating our data with a published embryonic atlas, we further propose a model in which *Bcl11b*-expressing subicular cells contribute to the CA fields, a trajectory that is lost upon DOT1L deletion.

## Results

### Multiome and spatial profiling of the control and DOT1L-deficient forebrain

Emx1-cre; Dot1l^fl/fl^ mice (DOT1L-KO) presented a disorganised hippocampus, affecting the CA fields and the DG region. As the morphological phenotype manifested between developmental stages E14.5 to P0 (**Fig. S1A**), we applied sc-spatial RNAseq at E16.5 (**Fig. 1A**), and scMultiome (snRNA and snATAC) at E16.5 and E18.5, and scRNA at P0 (**Fig. 1B, S1B**) on DOT1L-KO mice separately for the hippocampus and cerebral cortex. Separating both regions in scMultiome and scRNA aimed at a high sequencing depth within the hippocampal data, to expose the molecular alterations correlating with the phenotypic alterations, while keeping the cortical information to study DOT1L-dependent communalities or specialties between the adjacent anatomical regions (quality metrics of single-cell sequencing in **Fig. S1C, D**). All scRNA data together led the identification of distinct hippocampal and cortical cell populations in their spatial relations and resolution of a precise cellular taxonomy (**Fig. 1C**). The spatial data placed cortical (apical progenitors [AP], basal progenitor [BP], upper layer [UL] neuron, deep layer [DL] neuron, interneurons [INs],) and hippocampal cell populations (apical progenitors [AP], immature progenitor cells [IPC], cornu ammonis [CA] early, CA1, CA3, CA Subic, dentate gyrus [DG], subiculum [Subic]) in a continuous transcriptional space. This placement revealed that APs from both regions had overlapping transcriptional states, while neuronal populations diverge. This finding indicated first evidence in our datasets that hippocampal and cortical progenitor pools share early transcriptional identity before diverging through region-specific programs. For cell annotations of the hippocampus within our different data sets, we relied on a curated marker gene set, of which some examples are illustrated in **Fig. 1C** as dot plot, highlighting cell populations identified in P0 scRNA data. We highlighted the spatiotemporal conservation of the P0 marker gene set at earlier time points, by plotting their expression in the sc-spatial RNAseq at E16.5, and displayed ISH (*in situ* hybridisation) data represented in the Allen Brain Atlas of the developing mouse brain at E18.5. We observed a strong spatiotemporal conservation of the chosen markers, confirming precise cell annotations over different stages of hippocampal and cortical development.

**Figure 1.**
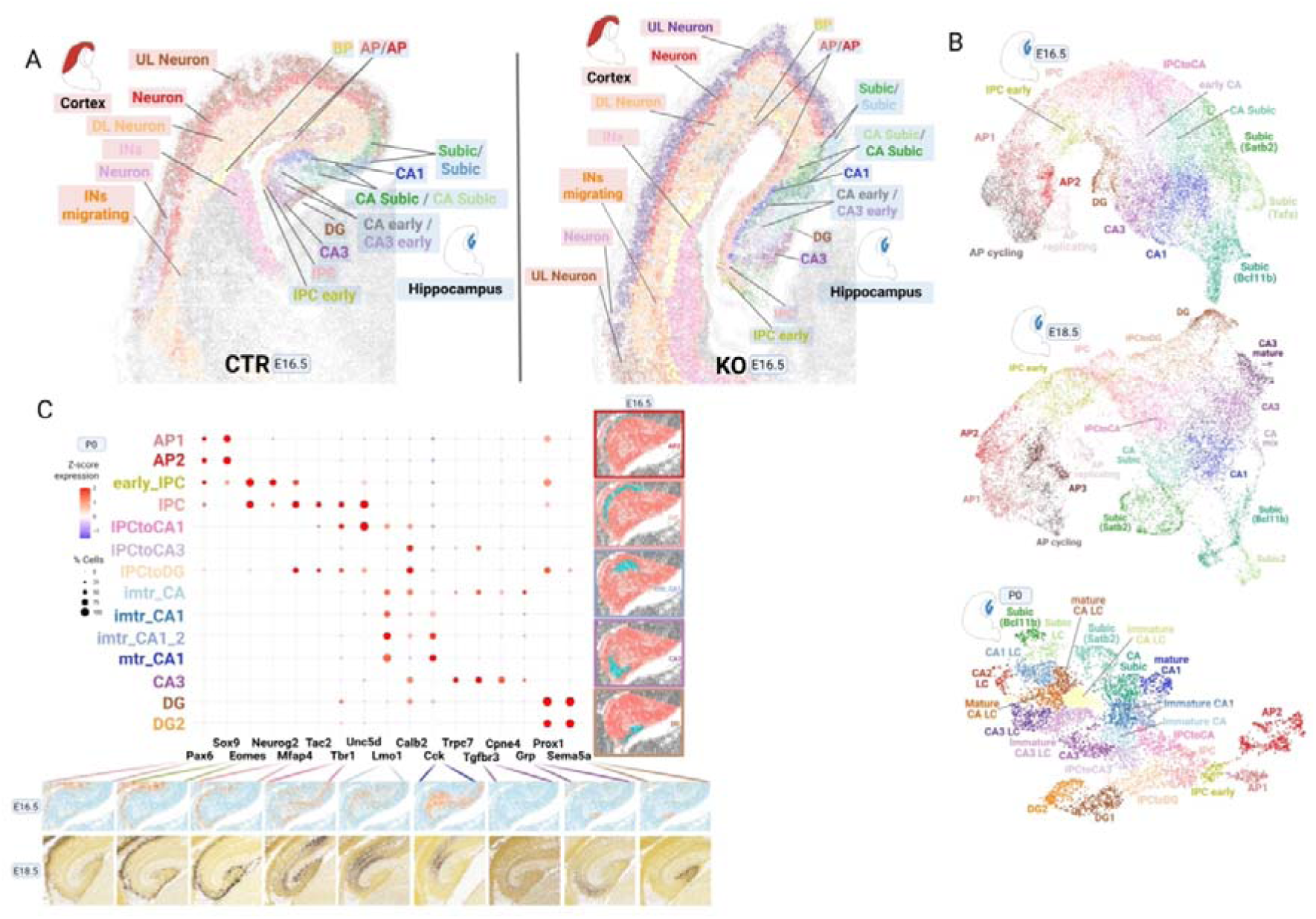
Integrated cell type atlas of the developing hippocampus. (**A**) Spatial embedding of the integrated single-cell transcriptomic dataset (E16.5), combining hippocampal and cortical cell populations from control embryo for control (left panel) or cKO (right panel). Annotated cell clusters are colour-coded, displaying cortical cell populations (upper-layer neurons [UL Neuron], deep-layer neurons [DL Neuron], interneurons [INs, INs migrating], basal progenitors [BP], apical progenitors [AP]), and specific hippocampal cell populations (IPC early, IPC, IPCtoCA, CA early/CA3 early, CA1, CA Subic, DG, Subic). **(B)** UMAP embedding of the E16.5, E18.5, P0 hippocampal single-cell RNA seq datasets from multiome sequencing, with cell cluster annotations: AP, early IPC, IPC, differentiating progenitors (IPCtoCA, IPCtoDG), CA, CA1, CA3, DG, CA Subic (mix), Subic (Satb2), and Subic (Bcl11b), of which the latter two indicate subtypes characterised by expression of the marker in brackets. **(C)** Bubble/dot plot showing Z-score-normalised expression (colour scale) and percentage of cells expressing (dot size) a chosen set of marker genes across hippocampal cell clusters at P0, showing *Pax6*, *Sox9*, *Eomes*, *Neurog2*, *Mfap4*, *Tac2*, *Unc5d*, *Tbr1*, *Lmo1*, *Calb2*, *Trpc7*, *Cck*, *Cpne4*, *Tgfbr3*, *Grp*, *Sema5a*, *Prox1*. Right panel: E16 spatial representation of the cluster corresponding to the cell type (from top to bottom) AP2, IPC, immature CA1, CA3, DG. Bottom panel: top row, spatial representation of selected P0 markers at E16.5 in CTR condition, and bottom row, *in situ* hybridisation of the same marker panel at E18.5, extracted from Allen brain atlas of the developing mouse brain as reference (https://mouse.brain-map.org/static/atlas). Both E16.5 and E18.5 representations of marker gene expressions confirm the spatial specificity of selected marker genes in distinct hippocampal cell populations. Abbreviations: *Apical progenitors (AP), basal progenitors (BP), intermediate progenitor cells (IPC), interneurons (INs), Cornu Ammonis (CA), Dentate Gyrus (DG), Subicular cells (Subic), UL (upper layers), DL (deep layers). Cells with low complexity expression programs (LC)*.

### DOT1L loss expands the subiculum and depletes CA3 and dentate neurons

All clusters in the hippocampal and cortical datasets from E16.5, E18.5 and P0 contained both control and mutant cells (**Fig. S2A**, **B**). Focusing on the hippocampus, we observed variable numbers of cells in specific populations depending on the genotype (**Fig. 2A-C**), with consistent changes of cell proportions across developmental stages in subiculum cells, which increased in the KO, and CA3 as well as DG cells, which decreased in the KO compared to CTR. CA1 cells decreased at the two later developmental stages, whereas progenitors showed variability in cell type proportions depending on subtype and age. Plotting the expression of *Pax6* (APs), *Eomes* (IPCs), *Cck* (CA1), *Cpne4* (CA3), *Grp* (CA3), *Grik4* (CA3) and *Prox1* (DG) in the E16.5 sc-spatial RNAseq, confirmed altered appearance between KO and CTR (**Fig. 2D**). A heatmap plot of differentially expressed hippocampal and cortical marker genes correlated with the cell proportion changes (**Fig. S2C-F**). Interestingly, subiculum neurons exhibited different expression changes compared to cortical neurons, indicating that they confine a specific neuronal subtype in the transition zone between the cortex and hippocampus.

**Figure 2.**
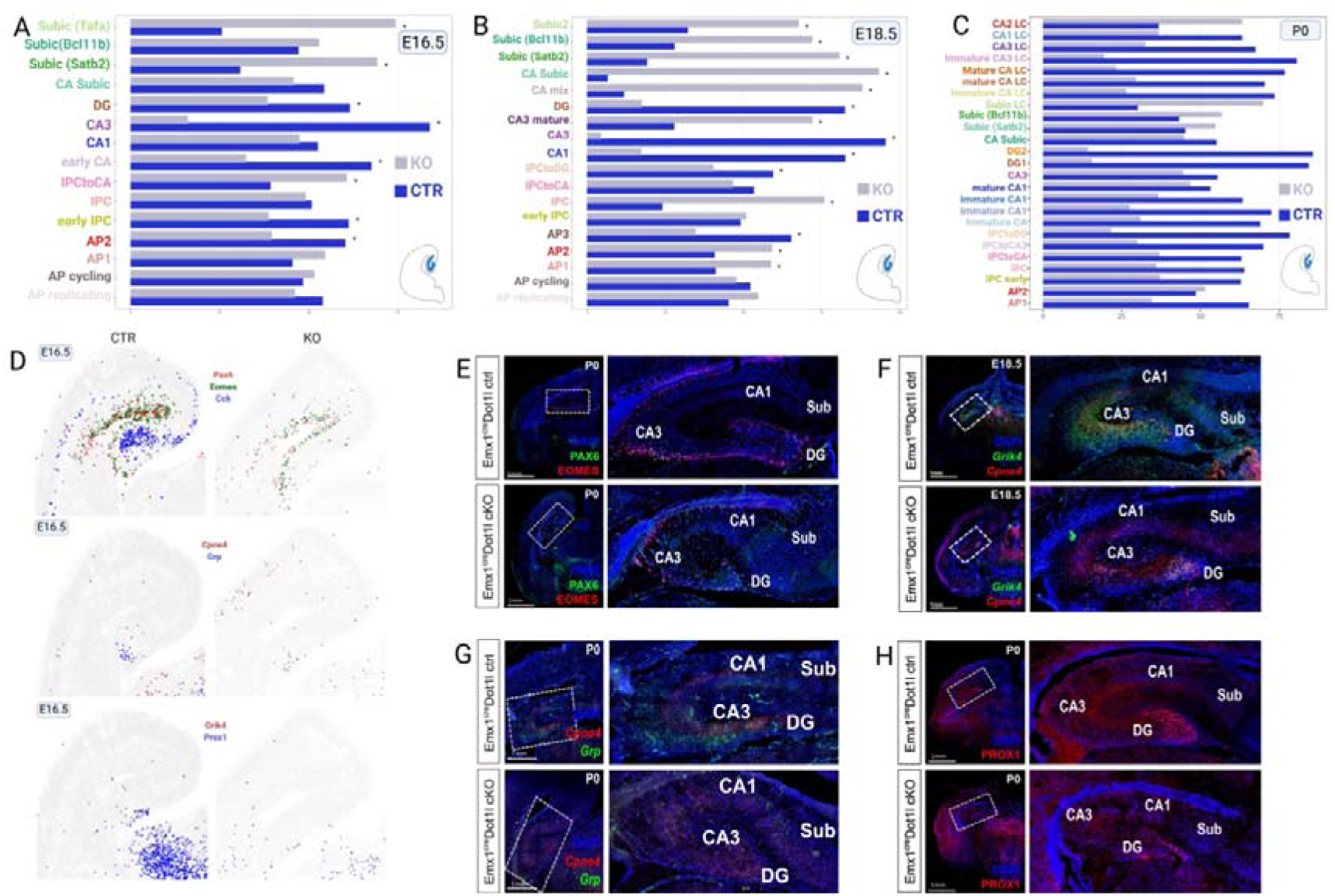
DOT1L deficiency changes cell proportions in specific hippocampal cell populations. (**A-C**) Bar plot showing the percentage of cells in each hippocampal cluster from KO (grey) and CTR (blue) samples at E16.5 **(A)**, E18.5 **(B)**, or P0 **(C)**. Asterisks (*) indicate clusters with statistically significant changes in cell proportions between conditions (adjusted P<0.05, Fisher’s test), assessable only in E16.5 and E18.5 data as displayed. **(D)** Spatial gene expression representation in the E16.5 hippocampus, showing the distribution of key cell identity markers in CTR (left) and KO (right) cells, markers coloured as follows (normalised expression ≥ 1): top panels: *Pax6* (red, APs), *Eomes* (green, IPC), *Cck* (blue, CA1); middle panels: *Cpne4* (red, subic, CA1, CA3), *Grp* (blue, CA3); lower panels: *Grik4* (red, CA3), *Prox1* (blue, DG). **(E)** Immunofluorescence staining on P0 sections of CTR (top) and KO (bottom) hippocampus for PAX6 (green) and EOMES (red), and DAPI counterstain (blue). Overview images (left) with boxed region selected for high-magnification representation (right) of the hippocampal formation are shown, with Subiculum (Sub), CA1, CA3 and DG regions indicated. Scale bars as indicated. **(F-G)** Single-molecule fluorescence *in situ* hybridisation (smFISH) on P0 sections of CTR (top) and KO (bottom) hippocampus for **(F)** *Cpne4* (red) and *Grik4* (green), and **(G)** *Cpne4* (red) and *Grp* (green), and DAPI (blue) counterstains. Images represented as in E. **(H)** Immunofluorescence staining on P0 sections of CTR (top) and KO (bottom) hippocampus for PROX1 (red) and DAPI counterstain (blue). Images represented as in E.

Immunostainings further confirmed the altered cell type composition in the developing hippocampus (**Fig. 2E-H**). PAX6 expression decreased only slightly in the KO compared to CTR, similar to EOMES^+^ IPCs, prominently thinning out towards CA3 and DG at P0 (**Fig. 2E**). *Cpne4* increased in the CA1 region and in the adjacent subiculum in KO (E18.5 and P0), whereas *Grik4^+^* (E18.5) and *Grp^+^* (P0) CA3 identity strongly reduced in KO (**Fig. 2F, G**). PROX1 expression in the DG decreased upon KO (P0) (**Fig. 2H**).

Functional GO-term enrichment analyses revealed across developmental time points in the hippocampus that DOT1L-KO decreased proliferative properties of progenitors, while advancing maturation of differentiated neurons including synapse organisation (**Fig. S3A-C**). These processes were affected similarly in other conditional DOT1L-KOs [16], and in further confirmation of DOT1L’s function as gate-keeper for premature differentiation of progenitors, we identified respective GO-terms enriched in our scRNA-data for the cerebral cortex as well (**Fig. S3D-F**).

### DOT1L controls instructive transcription factors shared by hippocampus and cortex

As DOT1L-KO affected similar biological processes in the developing hippocampus and cerebral cortex, we identified among the set of DEGs specific TFs implicated in neurogenesis. Comparative heatmaps displaying the top 5 most impacted TFs per cell type revealed DOT1L-dependent expression changes of TFs in both, hippocampus and cortex, at E16.5 (**Fig. 3A, D**), E18.5 (**Fig. 3B, E**), and P0 (**Fig. 3C, F**). At each time point a set of TFs was regulated in similar (green), or in opposing direction (red) in hippocampus and cortex, amongst TFs that were unique (black) for a timepoint. The cross-comparison over time and neuroanatomical structures revealed that DOT1L controlled *Lhx2*, *Zbtb20*, *Tcf4*, *Nfia,* and *Gli3* in all conditions, and *Satb2, Nfix, Sox5,* and *Kcnip1* in five out of six conditions. Further TFs appeared, but in more restricted overlaps, indicating together a substantial degree of conserved targets controlled by DOT1L in the hippocampus and cortex. We plotted *Satb2, Bcl11b, Zbtb20, Lhx2, Tbr1,* and *Tcf4* expression in the E16.5 spatial scRNA data (**Fig. 3G**), which corroborated spatial differences with altered expression domains for these marker TFs. Our data thus supported the view that the epigenetic modifier DOT1L is a key upstream regulator of cortical and hippocampal TF-controlled expression programs.

**Figure 3.**
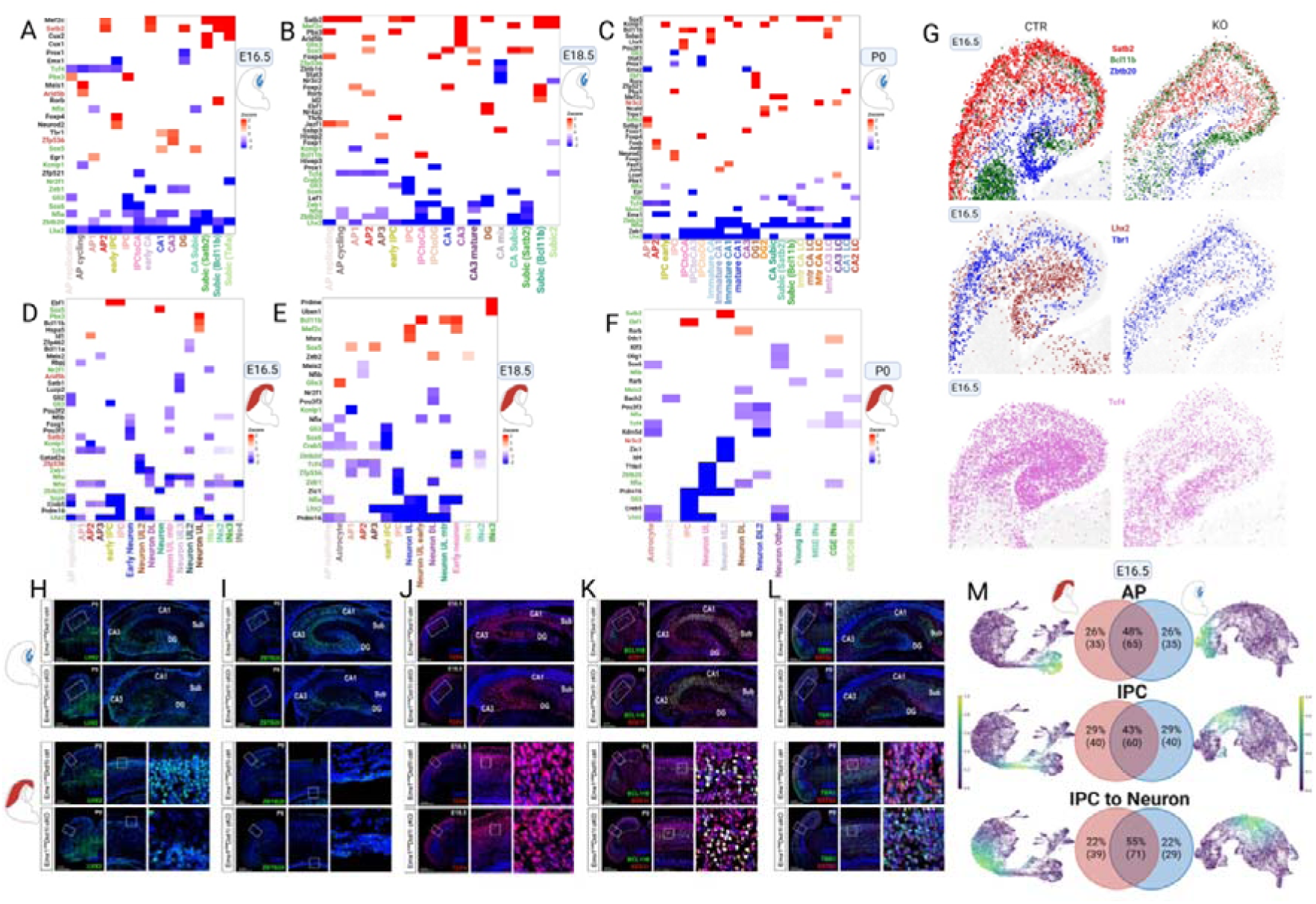
DOT1L is an upstream regulator of instructive hippocampal and cortical transcription factors. (**A-F**) Heatmap of Z-score-normalised expression of top 5 (most impacted) transcription factors per cell type and condition for **(A)** hippocampal and **(D)** cortical cells at E16.5, **(B)** hippocampal and **(E)** cortical cells at E18.5, **(C)** hippocampal and **(F)** cortical cells at P0. TFs are coloured when they are found changing in both system (same time point), with TF changing in the same direction (green), and TF impacted in opposite directions (red). **(G)** Spatial gene expression representation in the E16.5 hippocampus, showing the distribution of key cell identity markers in CTR (left) and KO (right) cells, markers coloured as follows (normalised expression ≥ 1): top panels: *Satb2* (red), *Bcl11b* (green), *Zbtb20* (blue); middle panels: *Lhx2* (brown), *Tbr1* (blue); lower panels: *Tcf4* (pink). **(H-L)** Immunofluorescence stainings of P0 and E18.5 sections of CTR (top panels) and KO (lower panels) for hippocampus (top) and cortex (bottom), stained for **(H)** LHX2 (green), **(I)** ZBTB20 (green), **(J)** TCF4 (red), **(K)** BCL11B/SOX11 (green/red co-stain), and **(L)** TBR1/SATB2 (green/red co-stain). Overview shown of the left, and high-magnification selection of the boxed region shown right, with labels of CA1, CA3, Sub and DG regions. Scale bars as indicated. **(M)** Venn diagrams (middle) showing the overlap of gene expression program (GEP) genes between cortex (red, left) and hippocampus (blue, right) for three selected programs from apical progenitors (AP), intermediate progenitor cells (IPC) and IPC-to-neuron transitioning cells. Percentages of genes shared between programs in cortex and hippocampus (overlap), or unique to each condition are indicated. Left, right panels: UMAP projections display the continuous expression score of the respective GEP from the cortex (left) or hippocampus (right) program within the respective cell population, colour-coded from low (purple) to high (yellow).

Immunostainings of LHX2, ZBTB20, and TCF4 for both hippocampus and cortex also confirmed their misexpression upon DOT1L-LOF at the later developmental time points E18.5 or P0, respectively. LHX2 reduced in both neuroanatomical locations; ZBTB20 mainly decreased in hippocampus KO, whereas its expression was relatively sparse in the cortex, with seemingly lower signal in the mutant; TCF4 expression decreased upon KO in the progenitor cells of the hippocampus, with a less organised pattern, similar to the cortex. The cortical TCF4 signal distributed with a different subcellular localisation (**Fig. 3H-J**). Canonical cortical plate (CP) markers SOX11 and BCL11B, expressed by early-born neurons, and SATB2, expressed by late-born neurons, showed different staining patterns in the mutant developing CP, with extended expression domains in the subiculum and CA fields in the hippocampus (**Fig. 3K, L**). TBR1, expressed in DL and UL neurons, and activated by loss of DOT1L in UL (**Fig. 3L**) [16], indicated an extended subiculum in the mutants as well. Whereas the CP expression domains of SOX11, BCL11B, and TBR1 appeared enlarged, SATB2 was the only tested marker whose expression decreased upon the DOT1L-LOF.

We discovered an obvious overlap between the DOT1L-controlled hippocampus and cortical expression programs, but we still tried to identify also divergent gene expression at the origin of the differently structured regions. With the aim to identify differences during development between the cortex and hippocampus, we identified gene expression programs (GEPs) using the cNMF (concordant Non-negative Matrix Factorization) tool [19] in the hippocampus and cerebral cortex at E16.5 in the combined (KO and CTR cells) data (**Fig. 3M**). We limited the analysis of GEPs to the progenitor stages, i.e. APs, IPCs and IPCs differentiating to neurons as putative origins of neuronal divergence.

As expected, we observed a high overlap between cortical and hippocampal GEPs in the three progenitor populations, and this overlap outnumbered the GEPs specific for one of both structures. UMAP projections of GEPs scored from the respective region showed that the GEPs mapped to the correlating cell types (**Fig. 3M**). To identify differentially expressed TFs driving either communality or divergence between cortical and hippocampal APs as an example, we identified the TFs associated with an AP-specific GEP from either the hippocampus or the cortex dataset at E16.5 and E18.5 (**Fig. S4A, B**). However, we could not identify TFs expressed in strict regionalised patterns, when we plotted the AP enriched TFs in the E16.5 spatial data set (**Fig. S4C**). We noticed that the expression of TFs from the AP GEPs “hippocampus”, or “hippocampus and cortex” confined mainly to hippocampal APs, as expected, but that hippocampal IPCs expressed some TFs falling into the “cortex only” AP GEP (**Fig. S4A, B**). The spatial representation similarly showed enriched “hippocampus” and “hippocampus and cortex” TF expression near the ventricle, in both hippocampus and cortex, while the “cortex” GEP was not enriched specifically in the progenitor zones, but dispersed in the cortical plate as well as in the entire hippocampus primordium. This finding suggested that the “cortical” AP program is less restricted than the “hippocampus” AP GEP, and some constitutive TFs retained expression in different cell states beyond APs. We next plotted a dynamic representation of both expression and accessibility for the AP and IPC-to-Neuron GEPs from “cortex”, “hippocampus” and “hippocampus and cortex” within a pseudotime-resolved projection of the hippocampal cell states (**Fig. S4D**). This representation showed that hippocampal IPCs expressed the “cortex” predicted TFs, alongside corresponding accessibility changes specifically at the IPC stage. The accessibility changes were also sensitive to the DOT1L-LOF. This finding could indicate a hierarchy in which differences in accessibility in regard to the shown TF can explain hippocampal and cortical differences in GEPs rather than the expression of the TF itself.

These observations argue that regional differences between cortical and hippocampal programmes arise less from which transcription factors are expressed than from how their binding sites are made accessible. Differences in expression level and in regional maturation state are likely to contribute, but neither account for the accessibility changes we observed specifically at the IPC stage. We therefore focused on chromatin accessibility as the level at which DOT1L acts to orchestrate the transcription factors that drive neuronal differentiation in both regions.

### DOT1L sustains *Tcf4* and *Lhx2* expression through SOX2-bound accessible chromatin

DOT1L controlled the expression of instructive TFs, including *Lhx2*, *Zbtb20*, *Tcf4*, *Nfia,* and *Gli3*, all of which could contribute to impaired hippocampus development upon DOT1L-KO [20–23]. To take into account also differences of the epigenetic landscape as likely mechanism for the observed altered TF expression, we used SCENIC+ [24] on the scRNA and scATAC multiome data from E16.5 and E18.5, to predict gene regulatory networks (GRNs). Subsequently, we filtered the GRNs for the TFs among the top 5 DEGs per cell cluster (as shown in **Fig. 3A-F**) to assess derailed transcriptional control as driving force for the DOT1L-KO phenotype. Dot-plot heatmaps of this analysis showed the relative expression of the TF (colour-coded) and the enrichment score of an associated regulative region with altered accessibility (dot-size-coded) across hippocampal and cortical cell clusters, for CTR and KO independently (**Fig. 4A**). Here, TCF4, SOX5, and NFIA regulons were predicted in hippocampus and cortex at both time points and for both conditions; SOX6 was found in all conditions except for E16.5 hippocampus; LHX2, SOX2, PBX3, and MEF2C regulons were limited to one specific condition and time. All regulons showed changes when compared between CTR and KO condition, for some regulons these changes were, however, relatively mild. Most striking differences were observed for SOX5 in both hippocampus and cortex, and NFIA specifically in the hippocampus, and genotype-specific appearances of PBX3 in the hippocampus KO at E16.5, and LHX2 in the CTR cortex at E18.5 (**Fig. 4A**). Spatial projections of the GRNs for TCF4, SOX5, NFIA, LHX2 (**Fig. 4B**), PBX3 and MEF2C (**Fig. S5A**) in our spatial E16.5 data revealed indeed differential activity of target genes for these TF, showing mainly reduced GRN activity in the DOT1L-KO compared to the control, with the exception of SOX5. The number of SOX5 GRN expressing cells increased, especially in the subiculum. SOX binding motifs are highly similar for the different members of the family (**Fig. S5B**), but whereas SOX6 GRN activities were sparse in both hippocampus and cortex (**Fig. S5A**), the SOX2 GRN decreased upon DOT1L-KO (**Fig. 4B**), consistent with *in vitro* effects upon pharmacological DOT1L inhibition [25]. Using the scATAC-seq part of the multiome from the E16.5 hippocampus, we correlated expression levels and chromatin accessibility changes in the different cell population ordered in pseudotime for *Tcf4, Sox5, Nfia, Lhx2,* and *Sox2*. Both parameters showed different dynamics (**Fig. 4C**), indicating that in addition to chromatin accessibility altered histone modifications could affect the expression of the TFs upon DOT1L-KO. We shortlisted significantly differentially expressed and accessible TFs at E16.5 in the hippocampus, and surveyed presence or absence of selected histone marks (H3K79me2, H3K27me3, H3K27ac, H3K4me1 and me3) as revealed by quantitative ChIP-seq from NPCs [25], showing that indeed DOT1L-LOF correlated with altered histone modifications (**Fig. S5C, D**). By manual inspection we identified a set of TFs showing DOT1L-mediated alterations at RNA and ATAC level, and identified TF binding sites that could be implicated to regulate potentially expression of DOT1L target genes (**Fig. S5C**). Among those, we found SOX family binding sites enriched to control *Tcf4, Lhx2,* and *Zbtb20* (**Fig. S5B**). *Tcf4* and *Lhx2* were co-expressed with *Sox2* and *Sox5* in a subset of cells in the sc-spatial RNAseq at E16.5 (**Fig. 4D**), indicating that SOX2/5 could regulate *Tcf4* and *Lhx2*, in DOT1L-dependend manner as its LOF reduced the co-expressing cells. *Tcf4* and *Lhx*2 co-expression with *Sox2* in the hippocampus was comparably higher to *Sox5* (**Fig. 4D**). Since *Sox2* expression did not change itself upon DOT1L-KO (**Fig. 4C**), we hypothesised that altered SOX2 accessibility at the chromatin level might be the mechanism behind decreased *Tcf4* and *Lhx2* expression (**Fig. 4C**). Pseudobulk representation of ATAC profiles upon DOT1L-KO in the cortex and hippocampus, together with selected histone marks altered upon DOT1L inhibition in NPCs, revealed that several sites had decreased accessibility within the *Tcf4* and *Lhx2* genes, and that these sites had decreased H3K79me2 levels upon DOT1L inhibition (**Fig. 4E**). Better correlation between expression levels and chromatin accessibility resulted from the E16.5 sc-multiomics data from the hippocampus, in which the reduced *Tcf4* and *Lhx2* transcription in all cell types correlated with reduced accessibility at sites harbouring a SOX binding motif (**Fig. 4F**). The altered SOX accessibility at these sites was also observed within another scATAC-seq data set, deduced as single modality from the E16.5 hippocampus (**Fig. S5E, F**). As these findings strongly suggested transcriptional regulation of *Tcf4* and *Lhx2* through SOX TFs, we performed ChIP-qPCR, which indeed confirmed reduced binding of SOX2 within the *Lhx2* gene in hippocampus and cortex upon DOT1L-KO, notably, at two different sites (**Fig. 4G**). We concluded that DOT1L orchestrates CNS development by impacting different genomic loci in regard to accessibility and TF interpretation in a cell-type and region-specific manner.

**Figure 4.**
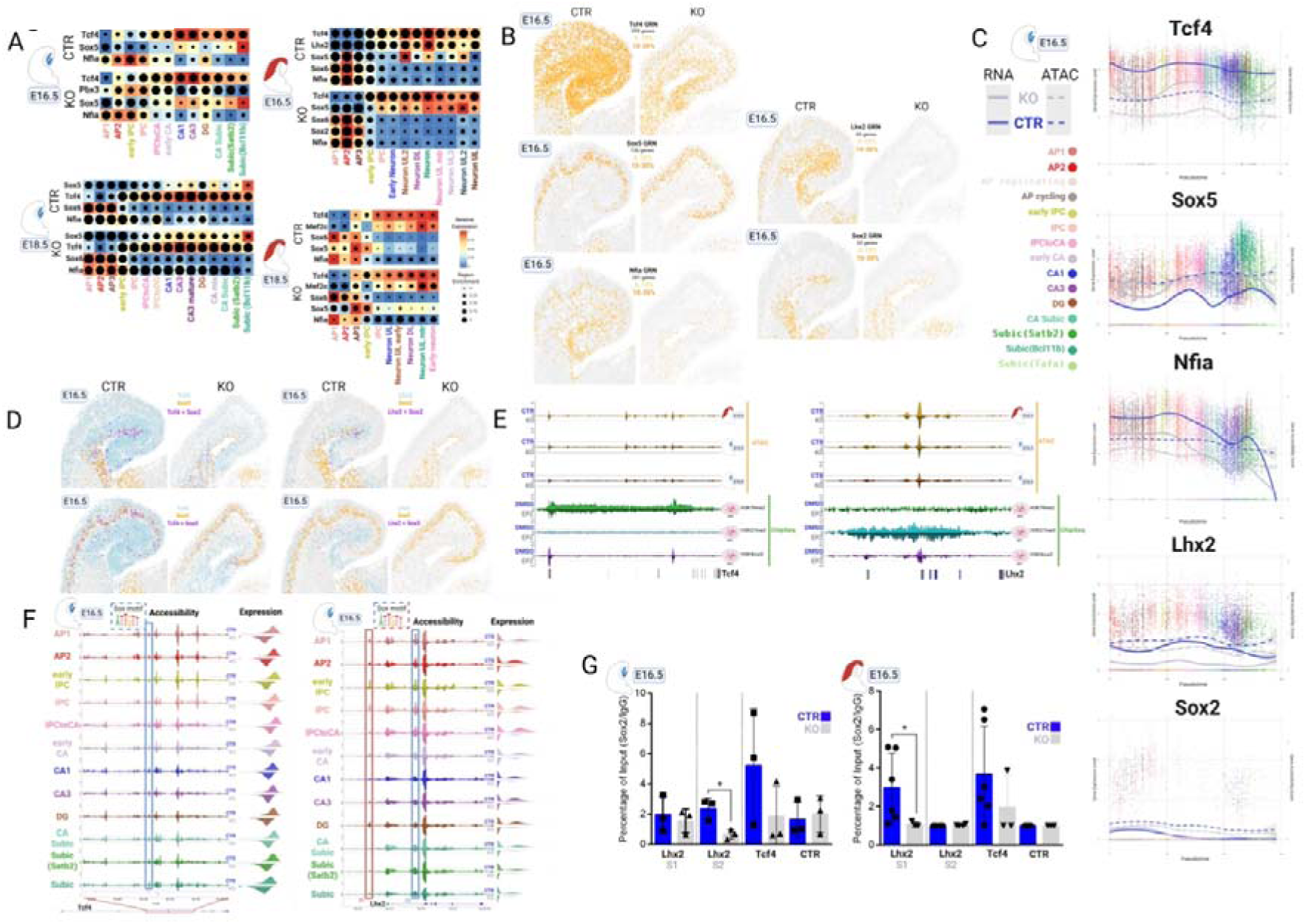
DOT1L regulates expression of instructive transcription factors by adapting chromatin accessibility. (**A**) Dot-plot heatmaps at E16.5 and E18.5 showing relative expression (colour) and region accessibility (dot size) for CTR (top) and KO (bottom) of SCENIC+ predicted gene regulatory network (GRN) across hippocampal (left) and cortical cell types (right). Only the GRNs for which the main TF (labelled on the right of each row) appears as a DEG in both hippocampus and cortex (highlighted in red or green in Fig. 3A) are shown. As SCENIC+ predictions derived from analysis based on the individual genotypes, CTR and KO cannot be compared directly; however, comparisons between cell types within one genotype are valid and altered dynamics between cell types (e.g. SOX5 at E16.5 in the hippocampus in CTR is relatively low expressed in progenitors and activated in CA1, whereas in KO it is already activated in IPC) can be deduced and illustrate DOT1L-dependent changes in the GRNs along the cell maturation axis. **(B)** Spatial projections of the *Tcf4*, *Sox5*, *Nfia*, *Lhx2,* and *Sox2* GRNs in CTR (left) and cKO (right) at E16.5 in sc-spatial RNAseq. Cells are coloured by RNA expression (normalised expression ≥ 1) of the genes corresponding to the GRN as predicted by SCENIC+. Colour intensity reflects the proportion of target genes in each regulon expressed per cell (0-100% scale). **(C)** Pseudotime expression and accessibility plots for *Tcf4, Sox5, Nfia, Lhx2,* and *Sox2* along the hippocampal differentiation pseudotime axis in CTR (blue) and KO (grey). Individual cell data points are colour-coded by cluster identity, and are positioned according to their expression (left y-axis) while the accessibility is shown on right y-axis. Solid lines represent smoothed expression along the trajectory, dashed line smoothed accessibility along the trajectory, showing DOT1L-dependent dysregulation of TF dynamics along the differentiation trajectories. **(D)** Spatial representation at E16.5 in sc-spatial RNAseq showing expression of target genes within the same or different cells. Cells are coloured by RNA expression (normalised expression ≥ 1) and shown on the left *Tcf4* (blue) with *Sox2* (orange, on top) or *Sox5* (orange, bottom), and on the right *Lhx2* (blue) with *Sox2* (orange, on top) or *Sox5* (orange, bottom), with cells co-expressing both markers highlighted in purple in CTR (left) and KO (right), showing reduced co-expression of *Tcf4* and *Lhx2* with *So*x*2* upon DOT1L-LOF. **(E)** Genome browser tracks showing chromatin accessibility (pseudobulk scATAC-seq CTR in upper, KO in lower part) from E16.5 cortex (top), E16.5 hippocampus (middle), and E18.5 hippocampus (bottom), together with selected histone modification profiles from NPCs treated with DMSO or Pinometostat (EPZ5676, EPZ) (H3K79me2; H3K27me3; H3K4me3 DMSO in upper, EPZ in lower part) at *Tcf4* and *Lhx2* gene loci, of which the gene structure is depicted in the lower parts. Reduced accessibility and altered histone marks are observed in both, DOT1L-KO and EPZ-treated conditions compared to controls. **(F)** Genome browser panels for *Tcf4* (left) and *Lhx2* (right) loci at E16.5 (hippocampus) for scMultiomic data. Each panel displays: left – chromatin accessibility (ATAC peaks comparison) tracks per cell type in CTR (upper part) and KO (lower part), coloured by cell type, with a blue-boxed SOX motif highlighted at the relevant regulatory region; right – gene expression ridge plots (density distributions, increasing expression from left to right) per cell type in CTR (upper) and KO (lower). In the *Lhx2* gene, the blue box represents the S2 site significantly changing SOX2 binding in hippocampus upon DOT1L-KO, while the red box marks the S1 SOX2 binding site, which showed significantly reduced binding of SOX2 in the cortex upon DOT1L-KO, according to Fig. 4G. Both, *Tcf4* and *Lhx2* had reduced expression and accessibility upon DOT1L LOF. **(G)** ChIP-qPCR quantification of SOX2 occupancy at *Lhx2* and *Tcf4* regulatory regions in E16.5 hippocampus (left) and cortex (right) in CTR (blue bars) and DOT1L-KO (grey bars) condition. Data are plotted as % of Input normalised to IgG. Error bars represent standard deviation. Asterisks indicate significant differences (*p< 0.05; Student’s t-test).

### DOT1L restricts *Bcl11b* and *Sox5*, which repress one another at DOT1L-sensitive sites

Despite DOT1L being mainly known as transcriptional activator, multiple reports recognise in addition repressive functions [25,26]. In this study, we observed that *Bcl11b* and *Sox5* increased in expression upon DOT1L-KO, consistent and indicative for early neurogenesis in the cortex (**Fig. 3D, E, K, 5A**). Both cortical layer markers, normally lowly expressed in the hippocampus, had higher expression especially in the subiculum/hippocampus transition zone (**Fig. 3A-C, 5B**). In contrast to BCL11B/SOX11 co-expression (**Fig. 3K**), we did not observe much overlap between *Sox2*, expressed in progenitors, and *Bcl11b*, transcribed in cortical neurons. But we observed additionally increased co-expression of *Bcl11b*/*Sox5* in the cortex, subiculum, and hippocampus, of *Bcl11b*/*Cck* in the subiculum and CA1 region, and *Bcl11b*/*Nr4a2* in the subiculum upon DOT1L-LOF compared to control (**Fig. 5B**). Pseudobulk representation of chromatin accessibility indicated several regulative chromatin regions in the *Bcl11b* and *Sox5* genes, which had different accessibilities upon DOT1L-KO. In NPCs, DOT1L inhibition reduced H3K79me2 levels at *Bcl11b*, without affecting H3K27me3 or H3K4me3, whereas the *Sox5* gene locus carried almost none of these epigenetic marks (**Fig. 5C**). This finding suggested that accessibility changes were most likely a driving force for *Bcl11b* and *Sox5* activation upon DOT1L-KO. Resolving the transcriptional changes in the different cell populations in the sc-Multiome data, we confirmed the general increase in *Bcl11b* and *Sox5* expression in the hippocampus cell lineages upon DOT1L-LOF (**Fig. 5D**). SOX5 acts as repressor for *Bcl11b* expression [27]. In accordance with this repressor function, we identified a site with reduced accessibility upon DOT1L-LOF in the *Bcl11b* gene that contained a SOX binding motif, which might be the underlying mechanisms of increased *Bcl11b* levels (**Fig. 5D**). Interestingly, the *Sox5* gene contained several sites with decreased accessibility upon DOT1L-LOF, one of which contained binding sites for SOX proteins concomitant with a BCL11B binding site. As BCL11B can act as repressor in association with the NURD complex [28], this finding implied an amplifying feedforward loop, engaged in the increased expression of both BCL11B and SOX5. This interdependence between *Sox5* and *Bcl11b* transcription appeared to be orchestrated by epigenetic mechanisms that depend on DOT1L.

**Figure 5.**
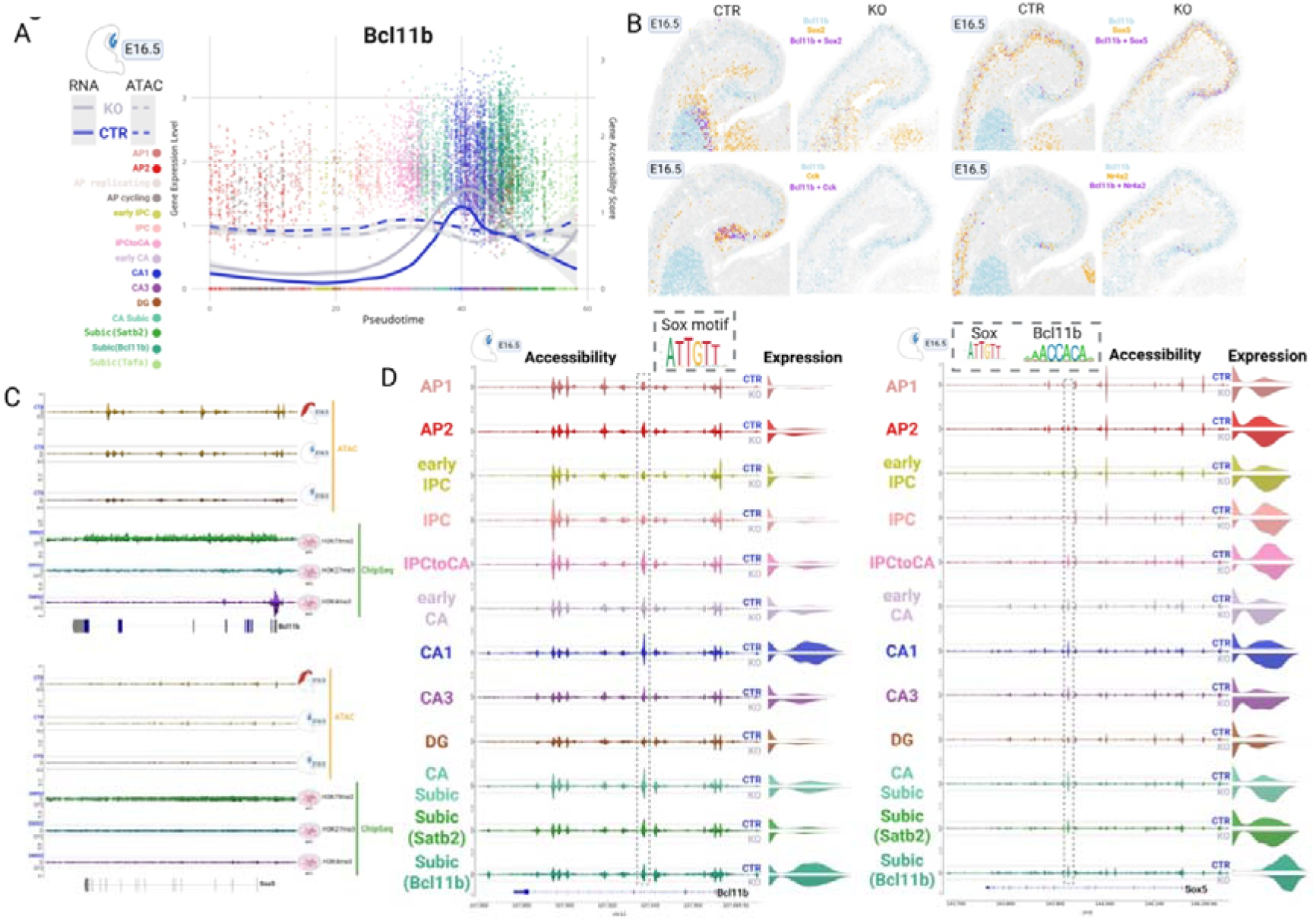
DOT1L limits expression of BCL11B and SOX5 which engage in a feed forward inhibition. (**A**) Pseudotime expression and accessibility plots for *Bcl11b* along the hippocampal differentiation pseudotime axis in CTR (blue line) and KO (grey line). Individual cell data points are colour-coded by cluster identity, and are positioned according to their expression (left y-axis) while accessibility is shown on right y-axis. Solid lines represent smoothed expression along the trajectory, dashed line smoothed accessibility along the trajectory, showing DOT1L-dependent dysregulation of *Bcl11b* expression dynamics along the differentiation trajectories. **(B)** Spatial representation at E16.5 in sc-spatial RNAseq showing expression of target genes within the same or different cells. Cells are coloured by RNA expression (normalised expression ≥ 1) and shown on top *Bcl11b* (blue) with *Sox2* (orange, left) or *Sox5* (orange, right), and on the bottom with *Cck* (orange, left), or with *Nr4a2* (orange, right), with cells co-expressing both markers highlighted in purple in CTR (left) and KO (right), showing increased co-expression of *Bcl11b* with *Sox5, or Nr4a2* upon DOT1L-LOF in the subiculum. **(C)** Genome browser tracks showing chromatin accessibility (pseudobulk scATAC-seq CTR in upper, KO in lower part) from E16.5 cortex (top), E16.5 hippocampus (middle), and E18.5 hippocampus (bottom), together with selected histone modification profiles from NPCs treated with DMSO or Pinometostat (EPZ5676, EPZ) (H3K79me2; H3K27me3; H3K4me3 DMSO in upper, EPZ in lower part) at *Bcl11b* and *Sox5* gene loci, of which the gene structure is depicted in the lower parts. Reduced accessibilities are observed in both, DOT1L-KO and EPZ-treated conditions compared to controls, but histone profiles seemed unchanged. **(D)** Genome browser panels for *Bcl11b* (left) and *Sox5* (right) loci at E16.5 (hippocampus) for scMultiomic data. Each panel displays: left – chromatin accessibility (ATAC peaks comparison) tracks per cell type in CTR (upper part) and KO (lower part), coloured by cell type, with a dashed-boxed SOX motif for *Bcl11b* and a dashed SOX/BCL11B motif highlighted at the relevant regulatory region; right – gene expression ridge plots (density distributions, increasing expression from left to right) per cell type in CTR (upper) and KO (lower). Both, *Bcl11b* and *Sox5* had increased expression but reduced accessibility upon DOT1L LOF, indicative of a negative feedback loop between BCL11B and SOX5.

Notably, the SOX binding site in the *Bcl11b* gene displayed a dynamic accessibility profile within the different hippocampal cell lineages. Progenitors showed lower accessibility at this site as compared to differentiating progenitors, i.e. IPC to CA, and maturing neurons, with the exception of DG neurons, which had equally low accessibility as progenitors. This cell-type specific dynamics could indicate that opening the site during differentiation might be necessary for hippocampal expression of *Bcl11b*. In the cortex though, SOX5 expression and concomitant binding to the regulative site could prevent activation of *Bcl11b* in a neuronal subset in the cortex and the subiculum (**Fig. 5B**). As the *Sox5* expression domain did not extend further than subiculum, i.e. not reaching the hippocampus, the site could stay accessible in the hippocampus.

### DOT1L loss reorganises predicted differentiation trajectories in the hippocampus

Within the subiculum/hippocampus transition zone a subset of cells co-expressed *Bcl11b*/*Nr4a2*, and cells co-expressing *Bcl11b*/*Cck* extended from the subiculum into the CA1-3 fields (**Fig. 5B**). Remarkably, the *Bcl11b/Cck* co-expression domain was completely lost in the DOT1L-KO. *Cck* expression in adult mice is confined to excitatory CA3 neurons [29], and part of the CA3 neurons appeared in decreased numbers in DOT1L-KO (**Fig. 2A-C**). Confirmative, we found a nearly complete loss of *Grik4* and *Grp* expression, both transcribed in the CA3 field (**Fig. 2F, G**). Together these findings suggested a developmental delay in the CA3 field and/or different developmental origins of CA3 neurons. In any of these cases, the CA3 field had notable dependency on proper DOT1L function. Interestingly, lineage tracing of E9.5 labelled progenitors lacked identification of shared clones between CA1 and CA3 neurons [10], a finding that might challenge the view of one common CA neuroepithelium [30]. Integrated with our findings, we speculated that *Bcl11b/Cck* co-expressing cells in the subiculum could have a connection to CA field determination, and that the DOT1L-KO phenotype presenting a specific reduction of CA3 neurons could expose deeper insights into CA-field cell lineage relationships.

To follow cell lineage trajectories in the developing hippocampus, we used Monocle 3 [31] to predict lineage trajectories in the hippocampus (**Fig. 6A-C**), separately for the E16.5, E18.5, and P0 data sets containing both CTR and KO cells. Similarly, we predicted the lineage trajectories in the cerebral cortex (**Fig. S6A-C**). Apart from known pathways linking APs and IPCs to CA fields, we observed a link between the subiculum and CA fields at all time points in the hippocampus. To unravel whether this link reflected an attribution caused by the DOT1L-LOF, we inspected Monocle 3 plots split by genotype (**Fig. 6D, S6D-F**). In CTR cells at E16.5, we observed two different trajectories that started either in APs or in the subiculum (from either *Bcl11b* or *Satb2* expressing subclusters), and connected to the CA1 and CA3 cell populations. Specifically, the direct trajectory from the *Bcl11b*+ subiculum cell cluster to the CA3 field was missing upon DOT1L LOF at this stage (**Fig. 6D**). The CA lineage trajectory at E16.5 contained a branch point in the IPCtoCA cell cluster, with one branch leading to early CA or CA1 and 3 neurons via the CA Subic transitioning cell cluster. In CTR, both the early CA lineage and the Subic (Bcl11b) were linked to the CA3 cell cluster, whereas these connections were missing in the KO. In KO, however, the Subic (Satb2) cluster was linked to the CA/Subic mix and the CA1 cluster. At E18.5 the Subic (Bcl11b) cluster was also linked to CA1 cells in the CTR. The KO kept a connection but with several alternative branches linking the CA field clusters (**Fig. S6D**). The link between APs and CA1 or 3 was observable as well. The connection of the Subic (Bcl11b) cluster to hippocampal cell clusters, including earlier differentiation states with low-complexity (LC) transcriptomes as well as more mature CA1 or CA3 states, was not predicted at P0 for CTR and KO (**Fig. S6E**), indicating that mostly the embryonic subiculum could contribute to CA field development. Control cells retained the differentiation trajectory from APs via IPCs to CA field neurons, whereas the mutant lacked links towards CA3 and DG identity. These predictions are consistent with a contribution of a *Bcl11b*-expressing subpopulation of the subiculum to the developing CA1 and CA3 fields, a connection that was present embryonically, absent at P0, and dependent on DOT1L function. One interpretation of these trajectories is that *Bcl11b*+ subicular cells provide a second source of CA neurons alongside APs of the hippocampal primordium. Such an arrangement would be compatible with a recent report in which subicular and CA1 neurons share a common developmental path [32].

**Figure 6.**
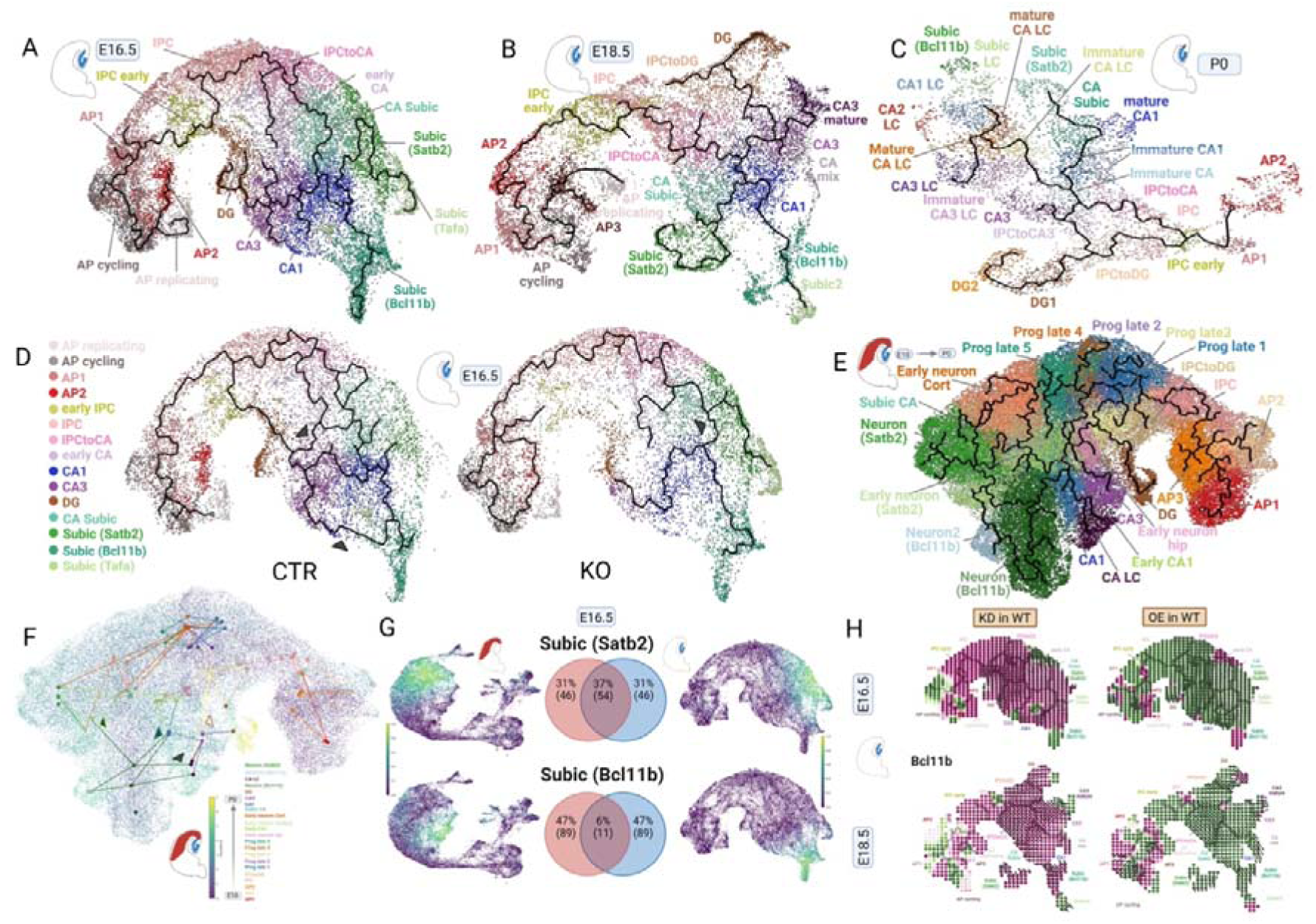
DOT1L regulates developmental trajectories in the hippocampus. (**A-C**) UMAP embedding with Monocle 3 trajectory of E16.5 hippocampal multiome **(A)**, E18.5 hippocampal multiome **(B),** and P0 hippocampal scRNAseq **(C)**, colour-coded by cell cluster identity. All clusters are labelled, illustrating the trajectory (monocle3 with k=10). **(D)** UMAP embedding of the E16.5 hippocampal multiome RNA seq dataset split by genotype, with trajectory from CTR (left) and DOT1L-KO (right), colour-coded by cell cluster identity. All clusters are labelled (AP replicating, AP cycling, AP1, AP2, early IPC, IPC, IPCtoCA, early CA, CA1, CA3, DG, CA Subic, Subic/Satb2, Subic and Subic/Tafa), illustrating the trajectory (monocle3 with k=10) prediction change upon DOT1L LOF. **(E)** UMAP embedding of the integrated (La Manno) E10-P0 cortical and hippocampal single-cell reference dataset, manually re-annotated. The UMAP illustrates the shared developmental trajectory from early embryonic to postnatal stages. Trajectory prediction from monocle3 (k=10). **(F)** Predicted lineage relationships from neighbour graph calculation, taking into account the real embryonic time. The cell’s colours represent the pseudotime calculation representative of the real embryonic time (scale given below the UMAP), while the nodes represent the cell-group representative of the respective cell cluster (coloured by cell type). The edges link the most similar cell-group from time N to N+1, and are coloured by the cell type of origin (from time N). Cluster annotations as given in the legend. Arrowheads depict important links mentioned in the text with the inner part coloured as the origin and external as the destination of the trajectory prediction. **(G)** Venn diagrams (middle) showing the overlap of gene expression program (GEP) genes between cortex (red, left) and hippocampus (blue, right) for two selected programs from Subic (Satb2) and Subic (Bcl11b). Percentages of genes shared between programs in cortex and hippocampus (overlap), or unique to each condition are indicated. Left, right panels: UMAP projections display the continuous expression score of the respective GEP from the cortex (left) or hippocampus (right) program within the respective cell population, colour-coded from low (purple) to high (yellow). **(H)** Representation in the UMAP dimension of CellOracle prediction for *Bcl11b* change in hippocampus. In the top row, prediction from E16.5 sc-multiome, on the bottom row, prediction from E18.5 sc-multiome. First column represents the *Bcl11b* Knock-Down simulation, the second column the Over-Expression simulation of the same gene. All simulations are done with WT cells only. The cluster name and delimintation (black line) where added to help the interpretation.

To increase the predictive power of this apparent lineage trajectory, we integrated our E16.5, E18.5, and P0 scRNA data sets with published cortical and hippocampal scRNA atlas data [33]. We included the developing stages E10 to P0, to substantially increase the number of hippocampus cells present in the integrated data (**Fig. S6F, G**). The Monocle 3 trajectory of these combined data representing cortical, subicular and hippocampus cells connected progenitors and neurons (**Fig. 6E**). However, the pseudotime projection output using Monocle 3 does not consider the temporal metrics, because it computes the shortest path distance along the principal graph from each cell to the root node, based solely on the gene expression matrices (**Fig. S6H**). It is therefore not able to consider the time of origin of the sample or cell cluster. To overcome this limitation in our time-sensitive developmental data set, we predicted the cell lineage trajectories using neighbour graph calculation [34] (**Fig. 6F**), which takes the real embryonic time into account. In this representation, the cell’s colour indicates the pseudotime calculation, while the nodes represent a group of several cells of the cell cluster, which is colour coded by the cell type. Based on gene expression, the links between the cell-group connect the most similar cell-group from time N to N+1 with the colour of the line representing the cell type of origin (i.e. from time N). Using this projection method, the trajectory prediction was similar to the one using Monocle 3 (as shown in **Fig. 6E**). Notably, this time-accounting prediction of cell trajectories highlighted again a connection between *Bcl11b*-expressing subiculum cells and CA3 as well as CA1 neurons (**Fig. 6F**). Moreover, the temporal directionality of this prediction placed the *Bcl11b+* subiculum cells at an earlier developmental time point compared to their linked CA1-3 cells, or to mature cortical *Bcl11b+* cells or *Satb2+* neurons. The prediction also suggested that *Satb2* expressing subiculum cells represented rather an end point than an origin, in contrast to the seemingly immature *Bcl11b+* subiculum cells, developing towards CA1-3 cell fate. APs or IPCs feeding into the CA1-3 lineages arose at the earliest time point in our data set.

To further support our hypothesis that *Bcl11b^+^* subiculum cells can adopt a CA fate, but not cortical *Bcl11b*-expressing neurons, we discriminated the GEPs in these two populations. The overlap between GEPs from *Satb2+* or *Bcl11b+* subiculum cells, localised in the vicinity to the developing hippocampus, with the cortical *Satb2-* or *Bcl11b-*expressing neurons (**Fig. 6G**) showed that the gene expression profiles were different in the Subic (Bcl11b) GEPs, as each prediction contained mainly genes unique to its region (only 6% common). The fraction of shared genes over subtypes was substantially smaller than for the AP/IPC population (**Fig. 3M**), or for *Satb2+* subiculum cells and cortical *Satb2+* neurons, having more commonly expressed genes (37%) compared to uniquely expressed genes. This finding illustrated the divergence of *Bcl11b+* cells between the cortex and subiculum, and supported our hypothesis of a potential contribution of the *Bcl11b+* subiculum cells to the embryonic hippocampus.

In-silico gene perturbation and prediction of cell fate changes [35], either deleting or overexpressing *Bcl11b* in the WT E16.5 and E18.5 sc-Multiome data, supported the link between the *Bcl11b+* subiculum cells and the developing hippocampus. Both at E16.5 and E18.5, reduced expression of *Bcl11b* generally altered cell fates towards less mature states, and indicated differentiation directions away from the Subic (Bcl11b) fate, towards hippocampal CA field identity (**Fig. 6H**). Conversely, overexpression of *Bcl11b* generally favoured more mature cell states, and promoted the transition of committed IPCs towards more mature CA neurons, as well as transition of CA1 and 3 neurons to Subic (Bcl11b). This was in accordance with our observed phenotype upon DOT1L-LOF, in which the derepression of BCL11B expands the subiculum at the expense of the CA1 and 3 fields (**Fig. 3K**).

## Discussion

Our analysis of DOT1L loss places the subiculum at the centre of the transition between cerebral cortex and hippocampus. Without DOT1L, the hippocampus formed with fewer CA neurons and an almost absent dentate gyrus, while the subiculum expanded. TCF4, ZBTB20 and LHX2 emerged as hippocampal organisers that DOT1L sustains, whereas BCL11B and SOX5 emerged as regulators that DOT1L restricts. Our trajectory analyses are consistent with a contribution of *Bcl11b*-expressing subicular cells to the CA1 and CA3 populations. The predicted path towards CA3 was the one most strongly affected by DOT1L loss, in parallel with the dentate trajectory, which was likewise nearly absent in the mutant.

### Hippocampal and cortical progenitors share transcriptional programmes and diverge at the IPC stage

Our data span the developmental window in which the mouse hippocampus is formed and resolve cell types and states at high resolution, complementing sequencing studies that have focused mainly on postnatal stages [32,36]. Comparing gene expression programmes (GEPs) between hippocampal and cortical populations, we found a 43-55% overlap across AP, IPC and IPC-to-neuron stages. We interpret this to mean that early progenitor identity is largely region-independent at the transcriptome level and that region-specific programmes emerge progressively as cells commit to neuronal fates. In line with previous work [5,32], APs in our data form a relatively homogeneous population that is distributed across clusters by state rather than by region. This homogeneity is highest in early IPCs and is also present in the integrated data set, which combines our cortical and hippocampal cells with published atlas data [32]. At subsequent stages, IPCs activate programmes that distinguish CA from DG fate, placing the first transcriptionally resolvable fate decision at the IPC stage.

### DOT1L acts as an upstream regulator of transcription factor activity across the dorsal telencephalon

Gene regulatory networks are driven by transcription factors and constrained by the chromatin landscape in which those factors operate. Our data identify DOT1L as one of the regulators that set this constraint.

Our data place DOT1L as upstream regulator of *Tcf4*, *Zbtb20,* and *Lhx2* transcription, all of which decrease upon DOT1L-LOF and impair hippocampus formation upon individual knockout [20–22]. Mechanistically, the decreased expression correlated with altered histone modification as well as reduced accessibility of Sox-motif-containing binding sites, of which we confirmed SOX2 as DOT1L-dependent regulator of *Lhx2* expression, at differing target sites in the hippocampus and cerebral cortex. The role for DOT1L to remodel accessibility of SOX2 binding sites *in vivo* in the CNS chromatin landscape is in accordance to our earlier observations, reporting similar effects for *in vitro* differentiated NPCs and pharmacological interference with DOT1L function [25]. Moreover, *Sox2* deletion disturbs hippocampus development in a comparable manner to DOT1L-KO [37,38], supporting functional interaction between DOT1L and SOX2. Strengthening an orchestrating role for DOT1L in hippocampus and cortical development, is the observation that the spatial co-expression of *Sox2* with each of its predicted target TFs (*Tcf4, Zbtb20*, *Lhx2*) is reduced in DOT1L-KO (**Fig. 4D, S7A**). The expression of several other SOX family members with important roles in hippocampus development [39–42], is under control of DOT1L (**Fig. S7B**) and [16]), and we acknowledge that other SOX member can also play a role regulating those key TFs, e.g. *Sox9* (**Fig. S7A, B**).

We discovered an interdependent transcriptional regulation of *Sox5* and *Bcl11b*, in a setting in which DOT1L impacts accessibility to regulative sites that can be interpreted by potential binding of BCL11B within *Sox5*, and SOX5 within *Bcl11b*. Both proteins are known repressors, and their interdependence can limit their expression. But in addition, other SOX members including *Sox11* can also impact the dynamics of the *Sox5*/*Bcl11b* interaction (**Fig. 5B, S7C, D**). As DOT1L-LOF results in reduced accessibility of the BCL11B and SOX5 binding sites in the respective other gene, the orchestrated de-repression of BCL11B and SOX5 expression can be strongly correlated to the observed phenotype of an extended subiculum at the expense of the hippocampus.

### *Bcl11b-*expressing subicular cells: a predicted trajectory towards the CA fields

Beyond the CA and DG malformations characterised above, our data indicate that DOT1L loss alters the specification of pyramidal neuron identity in the dorsal telencephalon, as defined by *Bcl11b* expression. In the integrated E10-P0 data set, *Bcl11b*+ neurons of the subiculum share lineage ancestry with their cortical counterparts but differ substantially in their gene expression programme, in contrast to *Satb2*+ subicular cells, which remain transcriptionally close to cortical *Satb2*+ neurons. We therefore propose a model in which immature *Bcl11b*+ neurons of the subiculum contribute to the embryonic hippocampus and to the establishment of the CA1 and CA3 fields, and in which DOT1L limits their subicular state. The model rests on trajectory inference and in silico perturbation rather than on lineage tracing, and it is supported by immunostainings showing BCL11B-expressing cells extending into a CA3 field (**Fig. 3K**) that contains few neurons expressing CA markers.

Our reported *Bcl11b*/*Sox5* interdependency offers indirect support for the model. Loss of SOX5 alters not only dentate gyrus morphology but also the layering of CA3 neurons [42], which is compatible with a contribution of *Bcl11b*/*Sox5*-positive subicular cells to the CA fields. We note as a limitation that these conclusions rest on predictions from our data. Single-cell resolved analysis of *Bcl11b*– or *Sox5*-conditional knockouts, and ultimately fate mapping of subicular cells, will be needed to test them.

In further support, a common regional origin would also fit the connectivity of the two structures, as CA1 neurons project onto the subiculum in a topographic order, with proximal CA1 connecting to distal subiculum and distal CA1 to proximal subiculum [43].

### Canonical and non-canonical DOT1L functions regulating chromatin accessibility

Our study is in further support of the role of DOT1L in placing an epigenetic barrier between cell state switching and in keeping the proper pace for maturation/differentiation during development [16,25,26]. This can be due to altered levels of methylated histone H3 at K79. In addition to direct DOT1L functions, the H3K79 methylation degree might be implicated in distinct chromatin interpretation. Recently, MEN1 and SMN, have been discovered as binders to H3K79me2 [44] or H3K79me1 [45]. *Men1* deficiency impacts forebrain development [46], whereas SMN-LOF impacts motor neuron development [45]; thus, interpretation of the DOT1L-mediated epigenetic landscape through specific readers seems associated with proper brain development.

However, how DOT1L regulates accessibility to the chromatin is still an open question as of yet. First, not all accessibility changes upon DOT1L-KO correlate equally with reduced H3K79me2 levels, consistent with our earlier observations using *in vitro* differentiated NPCs [25]. This observation implies that DOT1L impacts chromatin accessibility through mechanisms beyond its enzymatic activity, as described for other cell types [47,48]. One such mechanism involves crosstalk with H3K27me3: EZH2, which mediates H3K27me3 and impacts hippocampus development together with KMT5A [49], can be regulated in expression by DOT1L [50,51], and there is evidence of a transcription-independent crosstalk between H3K79me2 and H3K27me3 [26,52]. In addition, DOT1L cross-talks with histone acetylation [52,53], and the histone deacetylases HDAC1, 2 and 3 regulate hippocampus development [54,55], adding further layers to the upstream chromatin control mechanism. In addition, recent data identified specific effectors that impact chromatin accessibility independently of enzymatic activity [56], and DOT1L interacts with a subset of such effectors, including TAF and NAA members. The full complement of mechanisms by which DOT1L shapes the chromatin landscape during hippocampal neurogenesis remains nonetheless an important, but open question.

Together, our data show that DOT1L synchronises transcriptional and chromatin dynamics so that transcription factors can act on the expression of other instructive factors. We define a DOT1L-SOX axis acting on *Tcf4*, *Zbtb20*, *Lhx2* and *Bcl11b* in hippocampal and cortical development. Our data predict that this axis shapes the developing CA fields, and that their formation depends on the correct execution of transcriptional programmes in the subiculum.

## Methods

### Generation of DOT1L-cKO mice, dissection and genotyping

All animal experiments were approved by the animal welfare committees of the University of Freiburg and local authorities (G16/11). Emx1-cre [57] mice were kept on a C57BL6/J background and used to breed Emx1-Dot1l KO mice, Emx1cre/+;Dot1lfl/fl, while WT offspring correspond to Emx1+/+;Dot1lfl/fl, and Emx1+/+;Dot1lfl/+.

Adult pregnant animals were sacrificed by cervical dislocation for embryo collection at embryonic day (E) 16.5 or E18.5. The embryos were sacrificed by decapitation, similar to P0 newborn offspring. The brains isolated at defined embryonic stages were washed in cold phosphate-buffered saline (PBS) and then fixed in 4% PFA overnight at 4° C. For cryosections, fixed brains were incubated in 30% sucrose solution at 4° C until, embedded in tissue freezing medium (Leica Biosystems, Germany) and frozen at –80 °C. Forebrains were cut coronally into 16μm sections and mounted on Superfrost Plus Microscope Slides (Thermo Fisher, USA).

Genotyping was carried out by polymerase chain reaction (PCR) from tail DNA. Briefly, tail samples were lysed in QuickExtract DNA Extra Solution 2.0 (Lucigen, USA) and PCR reactions were carried out with GoTaq DNA polymerase and with the Primers: Emx1-Cre forward: 5’-ATGCTTCTGTCCGTTTGCCG-3’, Emx1-Cre reverse: 5’-CCTGTTTTGCACGTTCACCG-3’, DOT1L forward: 5’-GCCTACAGCCTTCATCATTC-3’, DOT1L reverse: 5’-CCCATACAGTACTCACCGGAT-3’.

In terms of replicates, we used two KO and two CTR animal for Cortex 16.5 [sc-multiome], 18.5[sc-multiome], P0[sc-RNA]; Hippocampus 16.5[sc-multiome], 18.5[sc-multiome], E16.5 [sc-ATAC]), and one KO, one CTR for hippocampus P0[sc-RNA] and sc-spatial E16.5 [sc-spatial].

### Chip-qPCR experiment

Frozen hippocampus or cortex tissues were washed once with 1 ml PBS before fixation with freshly prepared 1% PFA (Life Technologies) in PBS for 10 min at RT. Fixation was stopped with 125mM glycine, and fixed cells were washed 2 times with ice-cold PBS. Cells were collected in ice-cold PBS and centrifuged 5min at 500xg. Lysis Buffer (0.1% SDS, 1% TritonX, 150mM NaCl, 1mM EDTA, 10mM Tris HCl pH 8.0, Protease Inhibitor cocktail) was added to the pellet and incubated on ice for 5min. Shearing was performed by sonicating the samples 22 min/sample using the Covaris E220 with the settings: Duty Factor (DF) 140, Peak Incident Power (PIP) 5, Cycle per Burst (CB) 200. Chromatin was centrifuged for 5min at 13.000 rpm to remove debris and the chromatin samples were saved. Chromatin samples were precleared with protein G Dynabeads (Invitrogen) for 1 h at 4°C on a rotating wheel. Genomic DNA regions of interest were isolated using 6μg of Sox2 antibody (rabbit, 39843, Active Motif) and 6ug of IgG antibody (rabbit, C15410206, Diagenode) were used as control. Complexes were washed once with 1 ml of the following buffers: Wash Buffer I (20mM Tis Ph8, 2mM EDTAPh8, 150mM NaCl, 0.1%SDS, 1% Triton), Wash Buffer II (20mM Tis Ph8, 2mM EDTAPh8, 500mM NaCl, 0.1%SDS, 1% Triton), Wash Buffer III (20mM Tis Ph8, 2mM EDTAPh8, 250mM LiCl, 0.1%SDS, 1% Triton) and twice with 1ml of TE (20mM Tis Ph8, 2mM EDTAPh8). Bound chromatin fragments were eluted from the beads with Elution Buffer (1% SDS, 0.1M NaHCO3), and subjected to RNase and Proteinase K treatment. Crosslink was reversed by incubation overnight at 65°C, and ChIP DNA was purified by Qiagen MinElute kit according to the manufacturer’s instructions. Primers used for ChIP-qPCR are listed in Supplementary table 1.

### Immunostainings (IHC)

Embryonic mouse forebrain sections fixed on Superfrost Plus Microscope Slides (Thermo Fisher, USA) were surrounded with a hydrophobic pen and permeabilized and blocked with 10% normal donkey serum (NDS; Bio-Rad, USA)/ 0.1% Triton X-100 (Carl Roth, Germany)/ PBS for 1 h at room temperature (RT). Sections were incubated with primary antibodies diluted in the blocking solution over night at 4° C. After 3 washing steps with PBS/ 0.1% Triton X-100 the secondary antibodies (dilution 1:500) were applied in blocking solution and incubated for 1 h at room temperature. Sections were washed again 3 times with PBS and nuclei were stained with 4’,6-diamidino-2-phenylindole (DAPI, dilution 1:1000). After 3 final washing steps sections were mounted with Dako fluorescent mounting medium (Agilent Technologies, USA) and sealed with nail polish. The respective antibodies used are listed in Supplementary table 2.

### Hematoxylin & Eosin staining protocol

Embryonic mouse brain slides were first washed with tap water to remove the OCT embedding medium. Next, the samples were incubated with Mayer’s Hematoxylin (Sigma-Aldrich) for 3 min for nuclear staining, followed by one washing step with tap water for 2 min. Blueing was performed incubating the samples in 0.1% Ammonium water for 60 sec. Samples were then washed with distilled water for 2 min and counterstaining with Eosin Y (Sigma) was performed for 30 sec. Tissues were dehydrated twice in 95% ethanol depend the slides 10 times each, then transferred to 100% ethanol depend the slides 10 times for three times. Finally, slides were mounted with Dako fluorescent mounting medium (Agilent Technologies).

### Single molecule FISH (smFISH)

Brain tissue cryosections with a thickness of 16µm were processed following the RNAScope kit protocol, with some few modifications. Firstly, the tissue sections were incubated at 40°C for 1 h in the HybEZ hybridization oven (Advanced Cell Diagnostics, USA) to ensure adhesion of the tissue on the slides. The sections were then washed for 5 min in 1X PBS to remove the remaining tissue freezing medium. Afterwards tissue slides were treated with RNAscope Hydrogen Peroxide for 10 min at RT and the sections were immediately washed in deionized water. Secondly, the slides were put in a slide holder and incubated for 5 min inside a beaker filled with 1X RNAscope Target Retrieval Reagent preheated at approximately 95°C. At the end of the incubation time the slides were washed in deionized water, incubated in 100% Ethanol for 2 min, and then dried at RT. Afterwards, a hydrophobic pen was used to delineate the area around the sections and RNAscope ProteaseIII was added on top of the sections followed by incubation for 30 min at 40°C in the HybEZ hybridization oven. Thirdly, the slides were washed with deionized water and subjected to the corresponding hybridization and amplification steps in the HybEZ hybridization oven at 40°C. At this step the sections were incubated with the specific probes for 2 h. For the amplification, the sections were incubated with RNAscope Multiplexv2 Amp1 for 30 min, RNAscope Multiplexv2 Amp2 for 30 min and RNAscope Multiplexv2 Amp3 for 15 min, each step followed by two 2 min washing steps on Washing Buffer at RT. Fluorescent signal was revealed by incubation of the sections with RNAscope Multiplex FLv2 HRP-C specific reagents (C1, C2 or C3 depending on the probes channel) for 15 min, the respective fluorophore for 30 min and then RNAScope Multiplex FL v2 HRP Blocker for 15 min, each step followed by two 2 min washing steps on Washing Buffer at RT. In the case of double stainings the slides were incubated with the respective RNAscope Multiplex FL v2 HRP-C reagent targeting the second probe and the respective fluorophore following the same steps as above. All the incubation steps at 40°C were carried out inside an aluminium chamber containing the slides arranged on an ACD EZ-Batch Slide Rack and a deionized-water-moistened tissue. Finally, the slides were counterstained with DAPI for 30 sec at RT and mounted using Dako fluorescent mounting medium (Agilent Technologies, USA). The dyes used for signal detection were Opal Dye 520 and Opal Dye 570 (Akoya Biosciences, USA). The respective probes, as well as the fluorophore dilutions used in the different stainings, are listed in Supplementary table 3

### Image acquisition and processing

Images were acquired with Axio Imager M2 (Zeiss, Germany). High-resolution images were downscaled using GIMP (version 2.10.24) and figure panels were arranged using Inkscape (version 1.0.2: 394de47547, 2021-03-26).

### Multiome library preparation

Single-cell suspensions from embryonic brain regions were prepared with the Papain Dissociation System (Worthington) at 4°C, and only samples with >90% viability were used. Nuclei were extracted as per the 10X Genomics ATAC sequencing protocol (CG000169), counted with a Neubauer chamber, and processed into multiome libraries using Chromium X and Next GEM Multiome ATAC + Gene Expression kits (10X Genomics). Quality and concentration were verified on a TapeStation 4150 and Qubit 2.0, respectively.

### Independent scATAC-seq library preparation

Samples (E16.5 independent scATAC-seq) were collected, cell suspension was performed, and cell viability was assessed as mentioned above. Nuclei were isolated according to the 10x Genomics Nuclei Isolation for Single Cell ATAC Sequencing demonstrated protocol (CG000169), incubating the cells in lysis buffer for 5 min. Library preparation was performed with the 10X Genomics kit according to the manufacturer’s instructions (Chromium Next GEM Single Cell ATAC v1.1, 10X Genomics, CA, USA) aiming at 10.000 nuclei per sample. Single, non-overlapping sample indexes were used, libraries were pooled together and sequenced using a NovaSeq 6000 Illumina sequencer. bcl2fastq was run to get the raw FASTQ files.

### scMultiome data analysis

#### Data integration and quality control

Multiome Seurat objects were constructed from 10X Chromium single-cell RNA and ATAC sequencing data for E16/E18 mouse samples using the Signac (v1.16.0) [58] and Seurat (v5.4.0) [59] packages in R (v4.3.3). For each sample, gene expression and chromatin accessibility data were loaded from Cell Ranger ARC output using Read10X_h5(). ATAC data were processed with CreateChromatinAssay() using fragments files and gene annotations from EnsDb.Mmusculus.v79 (v2.99.0) with UCSC chromosome naming conventions.

To ensure consistent peak calling across samples, a unified peak set was generated by taking the genomic union of peaks from all individual samples using GenomicRanges::reduce(). Peaks were filtered to retain those between 20 and 10,000 base pairs in width. Each sample was then requantified against this unified peak set using FeatureMatrix() and CreateFragmentObject(). The resulting objects were merged into a single Seurat object using merge() with sample-specific cell identifier prefixes.

Quality control filtering was applied to retain nuclei based on the following criteria: fragment counts between 1,800 and 100,000, detected genes between 700 and 25,000, nucleosome signal <2 as calculated by NucleosomeSignal(), and TSS enrichment >2 as calculated by TSSEnrichment(). RNA data were normalised using the SCTransform method, which simultaneously normalises and corrects for technical covariates. Weighted nearest neighbour (WNN) integration was performed to combine RNA and ATAC modalities, followed by dimensionality reduction and clustering. Cluster-specific marker genes were identified for subsequent cell type annotation.

#### Cell type annotation and subsetting

Cell types were annotated based on known hippocampal and cortical marker genes. The merged multiome object was subsequently subset to retain only neurogenic progenitor and neuronal populations of interest. Principal component analysis (PCA) and uniform manifold approximation and projection (UMAP) were recomputed on the subset data, and cells were re-clustered to confirm the robustness of cluster assignments.

#### Visualization and differential expression

Comprehensive visualizations were generated to characterize the E16/E18 hippocampal and cortical multiome dataset. UMAP projections were produced to display sample distribution by genotype, sample origin, and cell type annotations. Cell type proportion differences between conditions were assessed using Fisher’s exact test to identify statistically significant compositional changes within replicates. Differential expression analysis was performed to identify genes upregulated in each cluster, either cluster vs other clusters for marker identification, or cluster CTR vs cluster KO for DEG identification using the standard Seurat method. Most of the results are visualized as heatmaps. Gene ontology (GO) enrichment analysis was conducted on differentially expressed genes (DEGs) using clusterProfiler (v4.10.1) to identify overrepresented biological processes and pathways.

#### ATAC-seq processing with ArchR

ATAC-seq data were prepared for downstream analysis using ArchR (v1.0.1) [60]. An ArchR project was created from the fragment files using createArrowFiles() and addGeneScoreMatrix(), and cell cluster annotations were transferred from the corresponding Seurat object using addCellColData() to ensure consistency between modalities. Quality filtering was applied using filterDoublets() and filterCells(), and coverage tracks were generated using getGroupSE() for visualization of chromatin accessibility at specific genomic loci. Sample identifiers were uniformly renamed to maintain consistent cell IDs throughout the pipeline. The ArchR project was subset to retain only cells with valid cluster annotations, and BigWig files were generated using getGroupBW() for visualization in the pyGenomeTracks (v3.9) [61].

#### Pseudotime trajectory analysis

Pseudotime trajectory analysis was performed using Monocle3 to investigate developmental dynamics within the E16/E18 hippocampal and cortical dataset. Multiple k values (ranging from 5 to 30) were evaluated for cluster graph construction to determine the optimal parameter for trajectory inference using cluster_cells() (k=10 was chosen as it showed highest consistency between time and region). Cells were ordered along pseudotime using learn_graph() and order_cells(), and trajectories were visualized with UMAP projections coloured by both cell type and pseudotime progression. The genotype specific predictions were processed independently with cell subsets from CTR or KO. In every case the root selection was done with the extremity branch in the AP cluster as start.

#### Gene expression program identification with cNMF

Concordant non-negative matrix factorization (cNMF, v1.7) was applied to the single-cell RNA sequencing data to identify recurrent gene expression programs (GEPs) across the hippocampal and cortical datasets. The analysis was performed separately for each region to capture specific transcriptional modules. The optimal number of programs was selected based on stability across random initializations and reconstruction error. The resulting gene expression programs were annotated by assessing their enrichment for known cell-type markers. Program activity scores were then computed for individual cells to characterize the distribution and functional relevance of each module across developmental trajectories. Each time the top 100 genes from each GEP were used for comparison between both regions. The specific program selected was based on appearance of the same program type/maturity stage in each region.

#### Gene regulatory network identification with SCENIC+

Gene regulatory networks were inferred using SCENIC+ (version 1.0a1). This approach integrates scATACseq data with scRNAseq data to predict TF-target gene interactions. The SCENIC+ analysis used data corresponding to either hippocampus or cortex for each genotype. The co-accessibility analysis was performed to identify enhancer-promoter interactions, and TF activity scores were calculated to infer regulatory networks for the CA lineage independently in both genotypes. Because the SCENIC+ predictions derived from analyses performed on each genotype individually, direct comparisons between CTR and KO are not valid. However, comparisons between cell types within a single genotype can be perform, and should thus be indicative of altered dynamics between cell types.

#### CellOracle prediction

To perform gene perturbation simulations, CellOracle was used (v0.18.0 with Python v3.8.20) [35]. It simulates gene expression changes to predict cellular transition trajectories for perturbed TFs. scRNA data was used as input, and the trajectory analysis was performed with Pseudotime_calculator function. Post-perturbation predicted states were calculated by oracle.simulate_shift(). Effect of perturbation was estimated by calculate_inner_product().

### Spatial Transcriptomics data extraction preprocessing and analysis

Mouse embryos were harvested at E16.5, the brains coated and fresh frozen, and sample quality assessed using a 2100 Bioanalyzer (Agilent), with only specimens exhibiting an RNA integrity number (RIN) > 7 proceeding further. Tissue sections of interest were placed onto (BMKGENE) gene expression chips, official protocol of BMKMANU S3000 Library Preparation kit was used. Data processing including barcode and UMI identification, read alignment to the reference genome, expression matrix generation, tissue boundary detection, and cell segmentation was carried out using BMKGENE’s BSTMatrix software.

Raw sequencing data and tissue images were analysed using BSTMatrix 2.0 to generate single cell level expression matrix. Data were further processed in R using Seurat framework (R – v 4.4.3, Seurat – v5.2.0). Cortical and hippocampal sub-regions were manually sub-sectioned using the Geometric package. Low-quality spots were filtered using the criteria: UMI count < 1200, spatial feature count < 500 and mitochondrial ratio > 10%. To have harmonized cell labels between scRNA-seq and spatial transcriptomics dataset, the spatial dataset was treated as standard scRNA-seq dataset for downstream processing. Genotypes were first merged and SCTransform was performed, followed by dimensionality reduction and clustering analysis across a range of resolutions (0.8-2.0). Manual cluster annotation was performed using marker gene information. Cluster assignments were then mapped back onto the tissue images to generate spatially resolved visualizations of cluster distribution.

### Integration of Public scRNA-seq Datasets

Our datasets comprised three developmental stages of the cortex (E12.5, E14.5, E16.5) and a postnatal day 0 (P0) hippocampal dataset (all independent scRNA-seq [excluding the sc-multiome]). These were integrated with a large public dataset from LaManno et al. [33], which contained cells from the developing forebrain across multiple stages. To focus the reference atlas on relevant cell populations, we filtered out undesired cell types (e.g. Astrocytes, undefined or “NA” clusters) and subsequently subset the individual datasets to retain only these curated cells.

The filtered and pre-processed datasets were concatenated into a single AnnData object, preserving batch and biological metadata. To identify the most informative genes for integration, we performed highly variable gene (HVG) selection, accounting for the different sample batches to avoid selecting genes that vary primarily due to technical artifacts. This step yielded a set of 3,000 highly variable genes that were used for dimensionality reduction and integration.

For the data integration, we employed the scVI (single-cell Variational Inference) model [62]. The maximum number of epochs was set dynamically as min(⌊(20,000 / N_cells) × 400⌋, 400), and the model was trained for this fixed number of epochs, following the recommended scVI training schedule for datasets of this size. The learned latent representations (X_scVI) were then extracted and used as the basis for constructing a nearest-neighbour graph. This graph was subsequently used to generate a UMAP visualisation of the integrated data, allowing for the assessment of batch mixing and the preservation of biological cell-type structure.

We calculated a trajectory taking into account the real time by adapting the method developed by the Allen Institute for Brain Science [63]. To model developmental transitions, we constructed a directed graph at the cluster level, leveraging both temporal and transcriptomic information. The analysis was performed on the integrated scVI latent space. First, cell clusters were binned into four major developmental time groups: E10-E12, E13-E14, E15-E16, and E17-P0. To estimate the probability of transitions between clusters across consecutive time points (e.g., E10-E12 to E13-E14), we employed a bootstrapped k-nearest neighbours (kNN) approach. For each pair of adjacent time bins, the latent space embeddings of cells from both time points were combined. In each of 100 bootstrap iterations, a random 5% of cells were removed to assess the stability to mild cell subsampling.

For each cell at the later time point, its k = 50 nearest neighbours were identified among cells from the earlier time point; the cluster identities of these neighbours were then counted and row-normalized to construct a directed transition matrix whose entries give the probability that a later-time cell connects to each earlier-time cluster. This process resulted in a set of transition probability matrices (one for each consecutive time-point pair).

A directed cluster-level trajectory graph was then constructed from these transition matrices. To filter for biologically significant connections, a multi-factor score was calculated for each potential edge. To reduce spurious connections originating from small, low-abundance clusters, each potential edge was weighted by a cluster-size normalization factor, sqrt(pre_cluster_size / max_cluster_size). This directed graph, representing the most probable lineage relationships between clusters, was used to calculate a graph-based pseudotime.

## Analysis of the epigenetic profiles

The histone ChIPseq data sets for NPC treated with DMSO or EPZ for 48h have been previously published [25] and the files are accessible at the Gene Expression Omnibus database under the accession number GSE135318 (GSM4005218: NPC48h_DMSO_H3K79me2_rep1; GSM4005234: NPC48h_EPZ_H3K79me2_rep1; GSM4005211: NPC48h_DMSO_H3K27me3_rep2; GSM4005227: NPC48h_EPZ_H3K27me3_rep2; GSM4005208: NPC48h_DMSO_H3K27ac_rep1; GSM4005224: NPC48h_EPZ_H3K27ac_rep1; GSM4005217: NPC48h_DMSO_H3K4me3_rep2; GSM4005233: NPC48h_EPZ_H3K4me3_rep2).

The independent scATACseq E16.5 cortex is accessible respectively via GEO (GSE293084). Histone profiles for the selected genes were plotted using the pyGenomeTracks [61] package (version 3.6).

## Data accessibility, interoperability and reproducibility

All data are available in GEO, and will be made available upon publication. LaManno dataset was used from GSE76381.

Bioinformatics script leading to figure plots and indexing files are deposited under the link https://github.com/johrollin/Dot1l_hippocampus; the process objects and script to generate them are available in https://doi.org/10.5281/zenodo.24439433.

## Acknowledgments

JR, CLF, MM, MH, TV and HB are members of the Deutsche Forschungsgemeinschaft (DFG, German Research Foundation)–funded 322977937/GRK2344 and thank for the support. MM and TM were also supported by the Max Planck Society and the DFG (GR4980/3-1). TV, MH, SMK, JR, BS and HB were supported by DFG Project-ID 499552394 — SFB 1597. The authors want to thank Stefanie Heidrich (Institute of Anatomy and Cell Biology, Department of Molecular Embryology, University Freiburg) for performing some initial staining experiments and for help with animal experimentation. Further, the authors thank the Freiburg Galaxy Server team, and all former and present members of the Vogel group, who contributed with discussion and data inspiring this work.

## Author contributions

TV conceptualized the study. CLF and TV designed the experimental strategy. CLF, AI, AC, BS performed the experiments. JR, and TV analyzed and interpreted data and results. MH, SMK, MM collaborated with the execution of the single-cell and provided input for data analysis. JR analyzed data and prepared figures. HB and TM supervised and provided input for data analysis. TV and JR wrote the manuscript and prepared the figures, with input from all co-authors. The manuscript was read and approved by all co-authors.

## Declaration of generative AI in scientific writing

During the preparation of this manuscript, the authors used Claude (Anthropic) to draft and edit parts the text for language, structure and consistency of style. The tool was not used to generate, analyse or interpret data, and it did not contribute to the scientific content. All suggested changes were reviewed and, where adopted, revised by the authors, who take full responsibility for the content of the publication.

