## Supplementary figures and table for "DOT1L couples chromatin accessibility to transcription factor networks that specify neuronal identity in the developing hippocampus and cortex"

### Figure S1

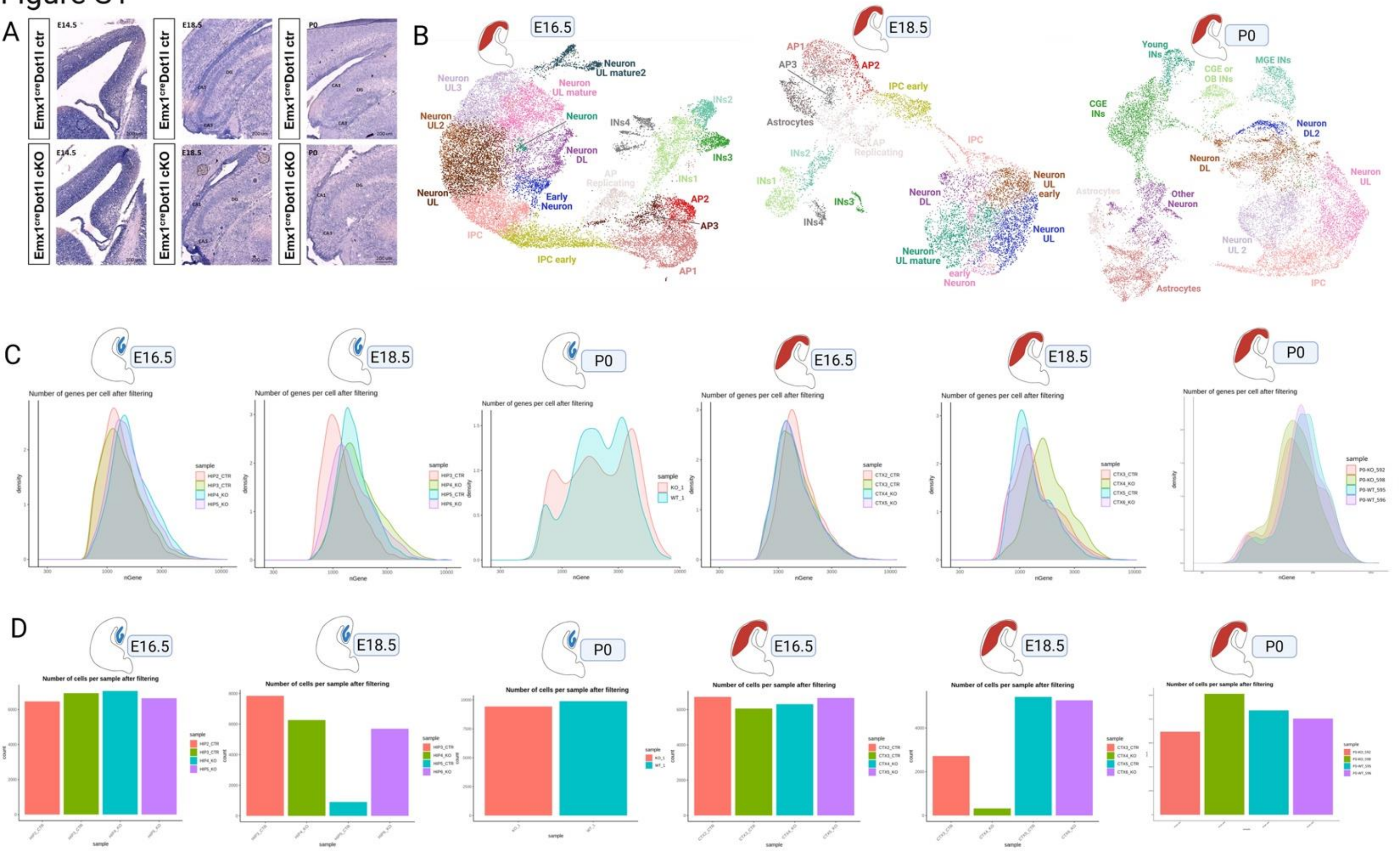


**Figure S1. ScRNAseq characterising the hippocampal and cortical phenotype of DOT1L LOF**

**(A)** H&E staining of the forebrains at E14.5, E18.5 and P0 of *Emx1*-cre DOT1L-CTR (top) and *Emx1*-cre DOT1L-KO (bottom) embryos, highlighting the altered hippocampal cytoarchitecture including a reduced DG in the KO. Scale bars as indicated.

**(B)** UMAP embedding of E16.5, E18.5, P0 scRNAseq of cortical cells with cell cluster annotations.

**(C)** Density plots representing the number of gene per cell (after QC filtering) per replica for each time point (E16.5, E18.5 and P0) for both hippocampus and cortex.

**(D)** Barplots of cell counts per scRNAseq sample for each time point (E16.5, E18.5 and P0) for hippocampus and cortex.

### Figure S2

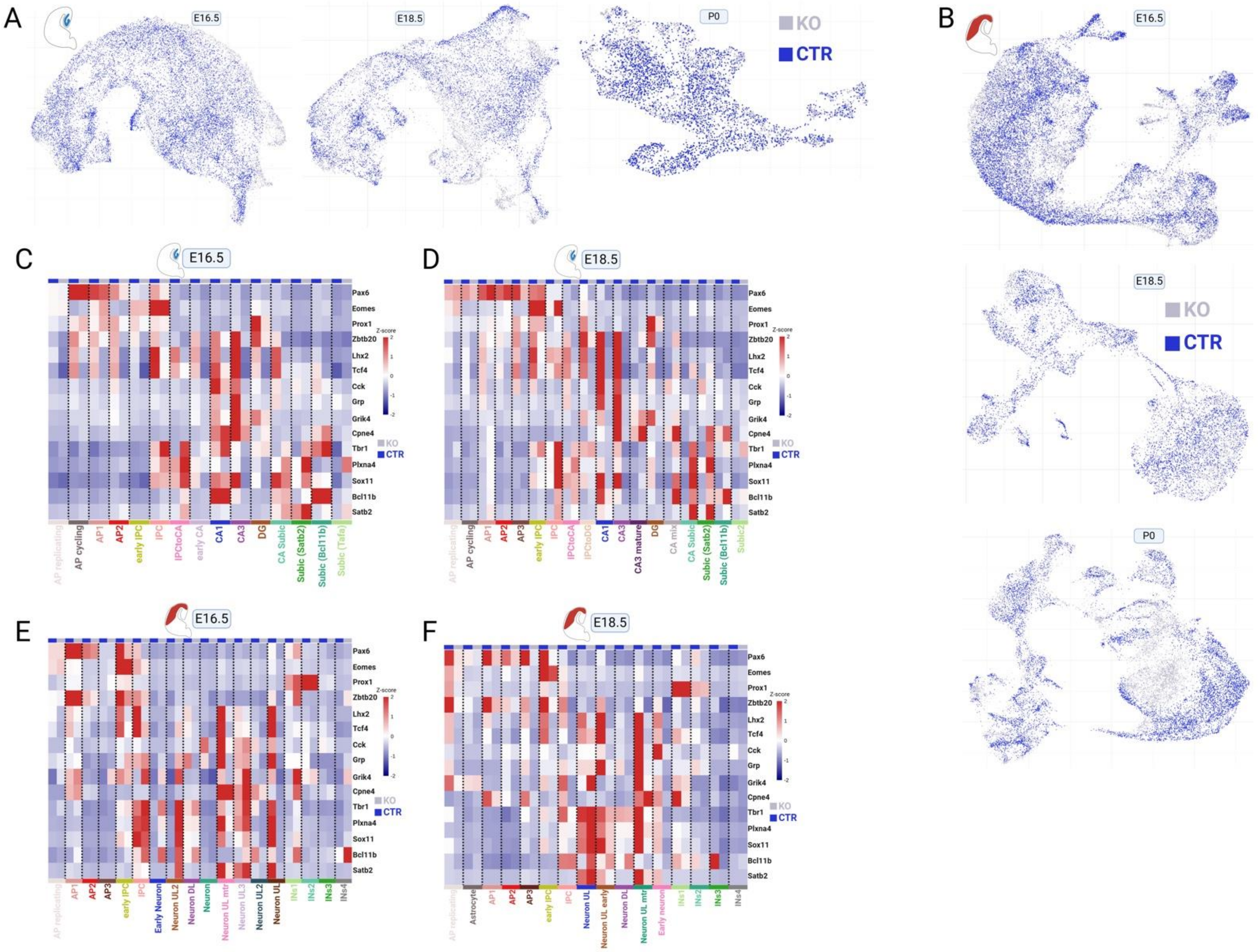



**Figure S2. Cell representations in scRNA datasets per genotype and enriched marker genes indicating cell identities**

**(A-B)** UMAP embeddings of the E16.5, E18.5, P0 hippocampus **(A)** and cortex **(B)** scRNAseq datasets coloured by genotype, CTR (blue) and KO (grey).

**(C-F)** Heatmaps showing the z-score normalised expression (red: high; blue: low) of key marker genes used for cell type annotation, separated according to cell-types and genotypes.

### Figure S3

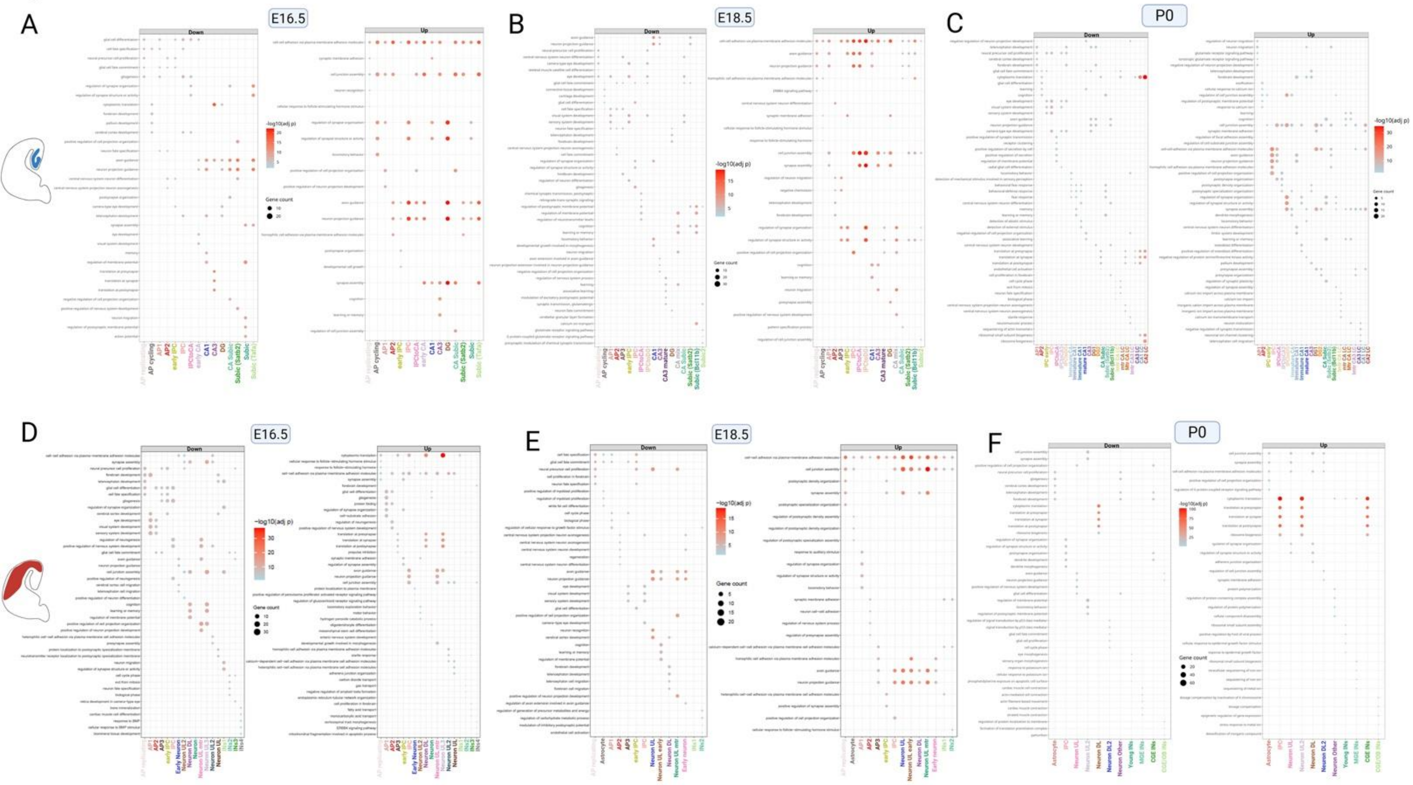



**Figure S3. Functional GO-term enrichment upon DOT1L LOF at different developmental time points in hippocampus and cerebral cortex.**

**(A-F)** Dotplot of GO-term enrichment of altered biological processes, deduced from gene sets that changed significantly (P-*value* $< 0.05$) in expression upon DOT1L-LOF in the respective cell clusters as indicated. Each plot represents enriched GO-terms at different a time point and within one of the regions indicated: E16.5 (A) hippocampus, (D) cortex, E18.5 (B) hippocampus, (E) cortex, and P0 (C) hippocampus, (F) cortex. Dot colour according to the -log10(adj p-value), and dot size according to the gene counts.

### Figure S4

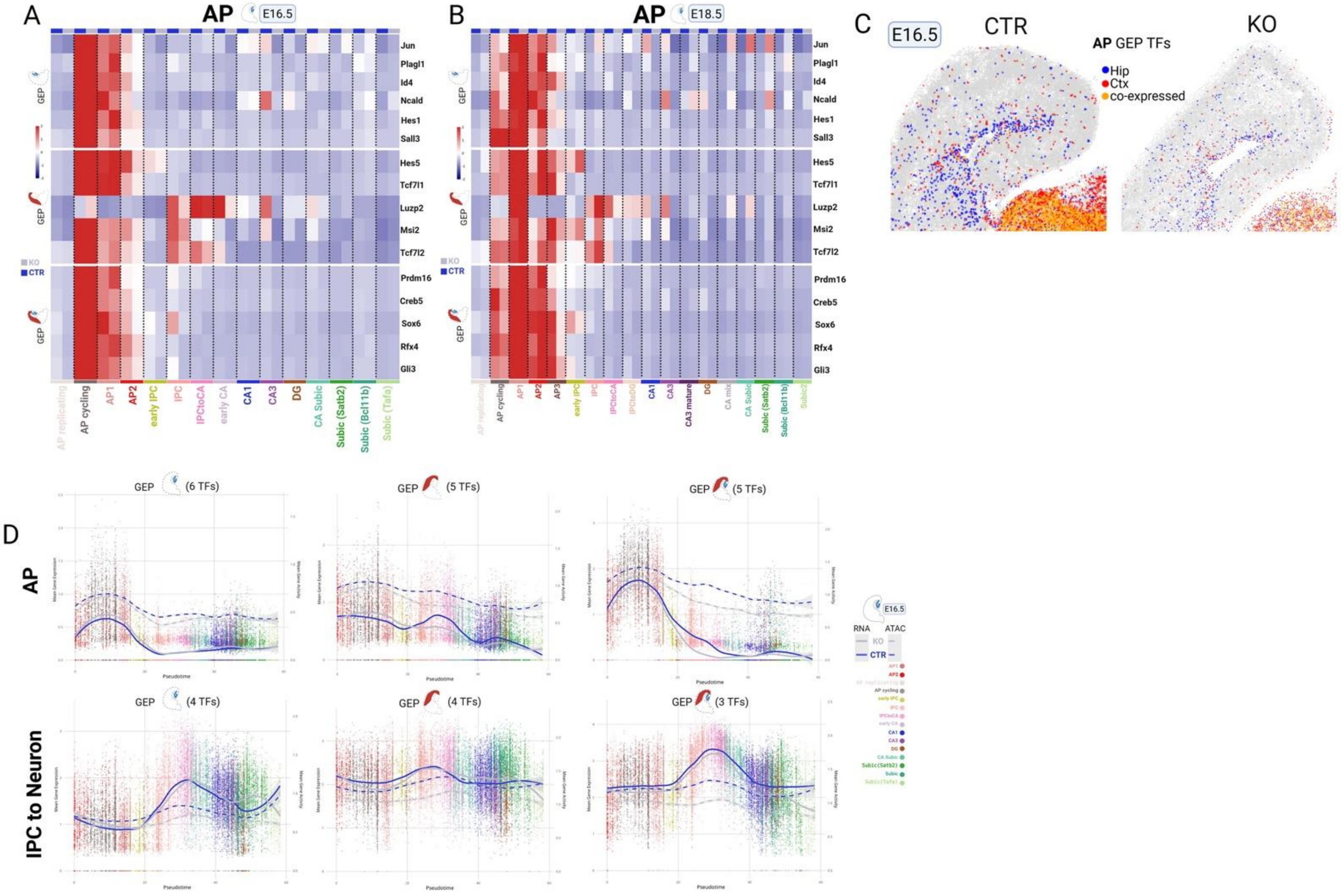


**Figure S4. GEP study show a shift upon DOT1L LOF in progenitor population**

**(A-B)** Heatmaps showing the z-score normalised expression (red: high; blue: low) of key TFs selected via GEP (AP) comparison per region (Cortex or Hippocampus scRNAseq), separated according to cell-types and genotypes in the hippocampus dataset for E16.5 5(A) and E18.5 (B). The region symbol is in discontinued line to symbolize the selection is done in the specified region GEP but the Z-score of the expression change is from the hippocampus dataset only.

**(C)** Spatial representation at E16.5 in sc-spatial RNAseq showing expression of GEP TFs within the same or different cells. TF selection is from **S4A** (hippocampus only and cortex only). Cells are coloured by RNA expression (normalised expression $\geq 1$, one gene is enough to colour) and show the six-hippocampus specific GEP TFs (blue), the 5-cortex specific GEP TFs (red), and the co-expressed from both set (orange) in CTR (left) and KO (right).

**(D)** Pseudotime expression and accessibility plots of key TFs selected via GEP (AP) comparison per region (Cortex or Hippocampus scRNAseq) along the hippocampal (E16.5, monocle K=10) differentiation pseudotime axis in CTR (blue line) and KO (grey line). Top row represents the AP GEPs selection, and bottom row the IPC to neuron GEP selection. Individual cell data points are colour-coded by cluster identity, and are positioned according to their expression (left y-axis) while accessibility is shown in right y-axis. Solid lines represent smoothed expression along the trajectory, dashed line smoothed accessibility along the trajectory.

### Figure S5

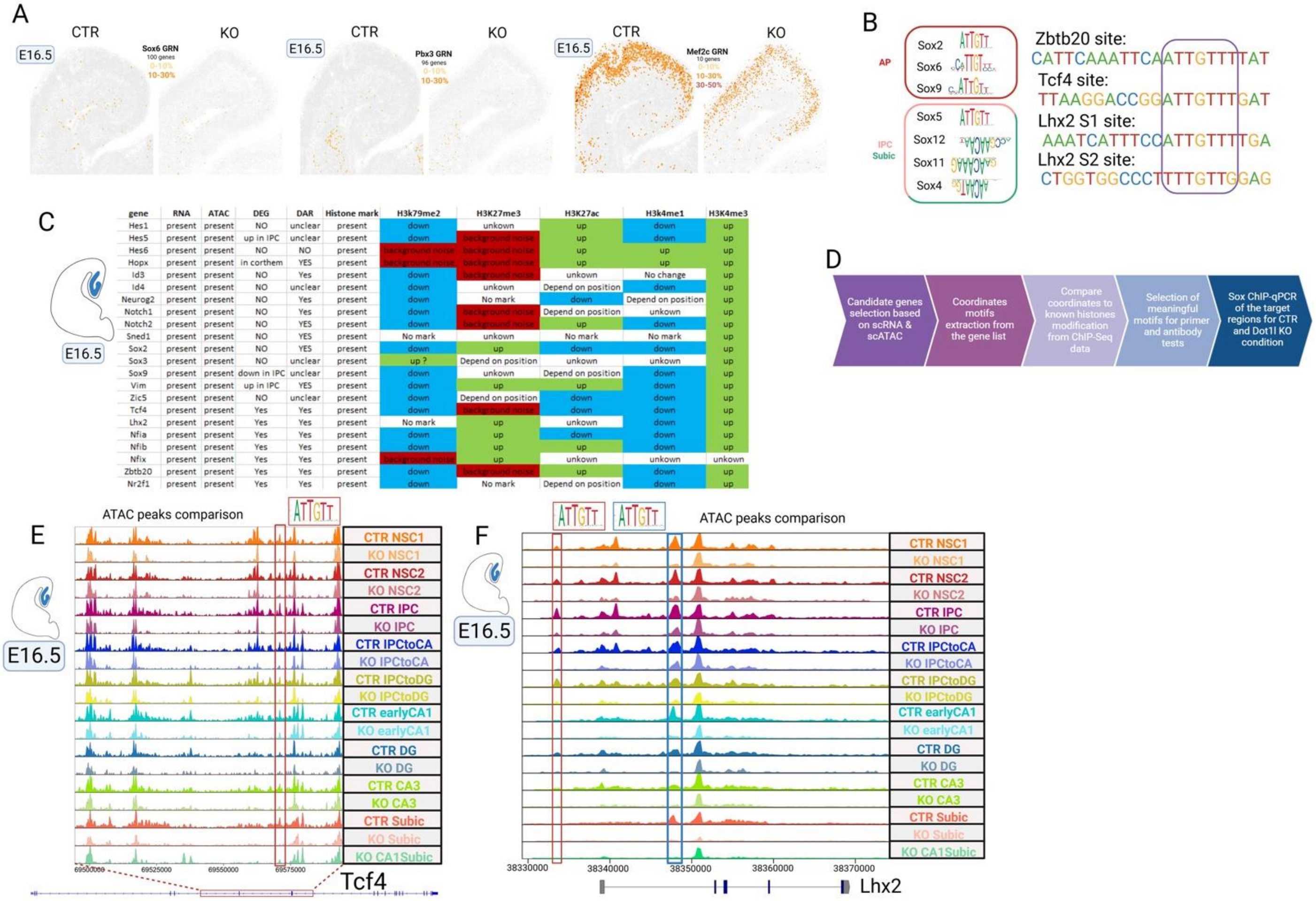



| gene | RNA | ATAC | DEG | DAR | Histone mark | H3k79me2 | H3K27me3 | H3K27ac | H3k4me1 | H3K4me3 |
| --- | --- | --- | --- | --- | --- | --- | --- | --- | --- | --- |
| Hes1 | present | present | NO | unclear | present | down | unkown | up | down | up |
| Hes5 | present | present | up in IPC | unclear | present | down | background noise | up | down | up |
| Hes6 | present | present | NO | NO | present | background noise | background noise | up | up | up |
| Hopx | present | present | in corthem | YES | present | background noise | background noise | up | up | up |
| Id3 | present | present | NO | Yes | present | down | background noise | unkown | No change | up |
| Id4 | present | present | NO | unclear | present | down | unkown | Depend on position | down | up |
| Neurog2 | present | present | NO | Yes | present | down | No mark | down | Depend on position | up |
| Notch1 | present | present | NO | Yes | present | down | background noise | Depend on position | unkown | up |
| Notch2 | present | present | NO | YES | present | down | background noise | up | down | up |
| Sned1 | present | present | NO | YES | present | No mark | unkown | No mark | No mark | up |
| Sox2 | present | present | NO | YES | present | down | up | down | down | up |
| Sox3 | present | present | NO | unclear | present | up ? | Depend on position | unkown | unkown | up |
| Sox9 | present | present | down in IPC | unclear | present | down | unkown | Depend on position | down | up |
| Vim | present | present | up in IPC | YES | present | down | up | up | down | up |
| Zic5 | present | present | NO | unclear | present | down | Depend on position | down | down | up |
| Tcf4 | present | present | Yes | Yes | present | down | background noise | down | down | up |
| Lhx2 | present | present | Yes | Yes | present | No mark | up | unkown | down | up |
| Nfia | present | present | Yes | Yes | present | down | up | down | down | up |
| Nfib | present | present | Yes | Yes | present | down | up | up | down | up |
| Nfix | present | present | Yes | Yes | present | background noise | up | unkown | unkown | unkown |
| Zbtb20 | present | present | Yes | Yes | present | down | background noise | up | down | up |
| Nr2f1 | present | present | Yes | Yes | present | down | No mark | Depend on position | down | up |

**Figure S5. DOT1L regulatory GRNs and identification of potential TF binding sites altered through DOT1L LOF in specific target regions**

**(A)** Spatial projections of the *Sox6* GRN (common CTR-KO genes E18 hippocampus selection), *Pbx3* GRN (cKO genes E16 hippocampus selection), *Mef2c* GRN (common CTR-KO genes E18 cortex selection) in CTR (left) and cKO (right) at E16.5. Cells are coloured by RNA expression (normalised expression ≥ 1) of the GRN genes as predicted by SCENIC (Fig. 4A). Colour intensity reflects the proportion of target genes in each regulon expressed per cell (0-100% scale).

**(B)** Predicted binding sites sequences for SOX family members at the target sites tested using ChIP-qPCR for being DOT1L-sensitive SOX2 binding sites.

**(C)** Summary table correlating genes with differential expression or accessibility, and specific histone modification changes. Based on this gene list, binding site coordinates were checked manually to select likely candidates for DOT1L-mediated regulation to determine the subset tested by ChIP-qPCR to confirm a predicted impact of DOT1L-KO.

**(D)** Description of the pipeline for TF binding motif selection. The selection was based on the differential accessibility of selected genes from the scRNAseq (DEG between genotypes or cell type marker).

**(E-F)** Track plot representing the epigenetic landscape from an independent scRNAseq, performed on E16.5 hippocampus cells. Track centre on *Tcf4* **(E)** gene locus, split by cell types and genotypes for accessibility changes, with a red-boxed Sox motif highlighted at the relevant regulatory region. **(F)** Epigenetic landscape of the *Lhx2* gene locus, split by cell types and genotypes for accessibility changes. The blue box represents the S2 site significantly changing in hippocampus, while the red box the S1 site significantly changing in cortex (in **Fig. 4G**).

Figure S6

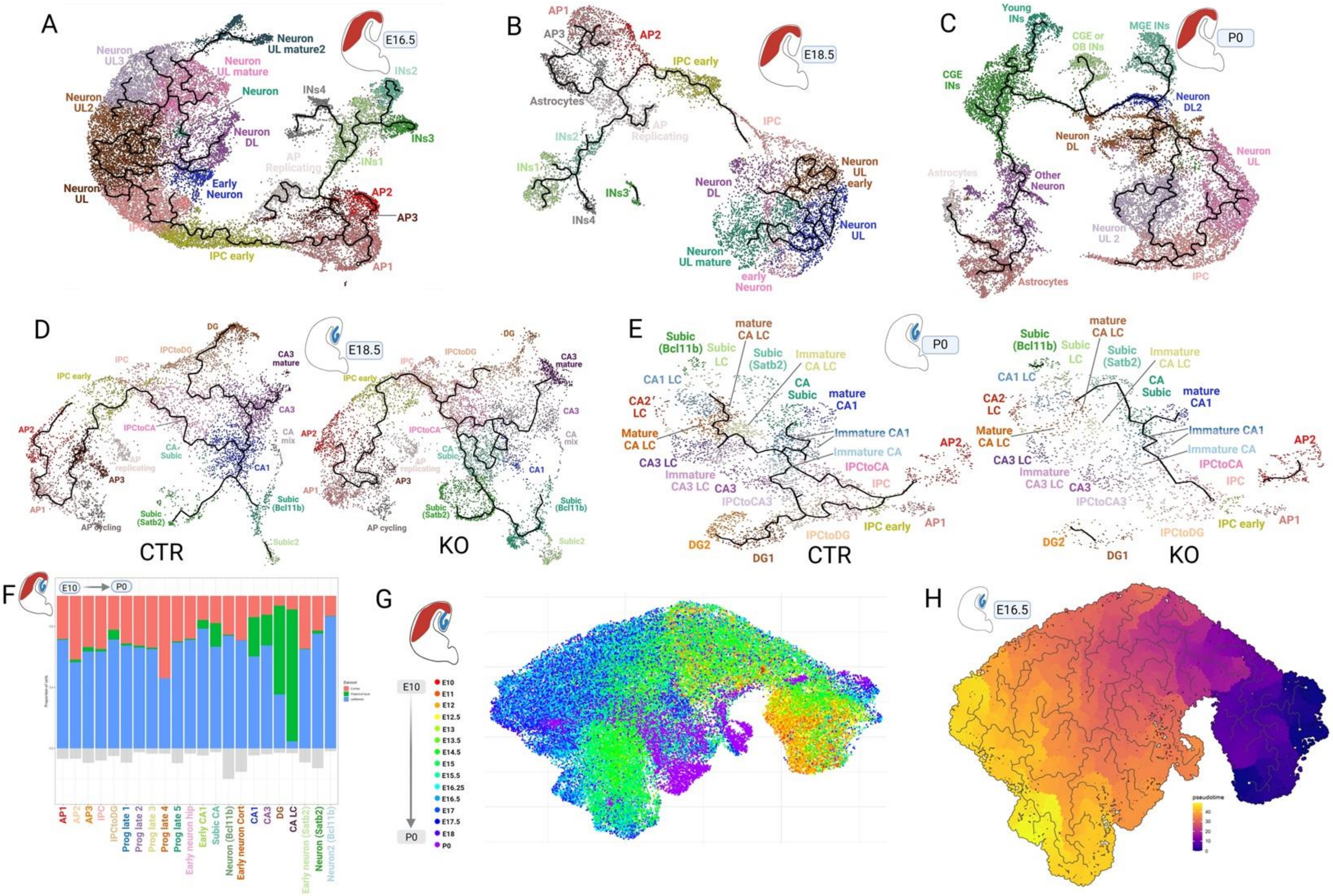



**Figure S6. DOT1L LOF alters developmental cell trajectories in the hippocampus and cerebral cortex**

**(A-C)** UMAP embedding with Monocle 3 trajectory of E16.5 cortex multiome **(A)**, E18.5 cortex multiome **(B)** and P0 cortex scRNAseq **(C)**, colour-coded by cell cluster identity. All clusters are labelled, illustrating the trajectory (monocle3 with k=10).

**(D-E)** UMAP embedding of E18.5 hippocampal multiome RNA seq dataset **(D),** and P0 hippocampal scRNA seq dataset **(E),** with trajectories from CTR (left) and DOT1L-KO (right), colour-coded by cell cluster identity. Illustrating the trajectory (monocle3 with k=10) prediction change upon DOT1L LOF.

**(F)** Barplot representing the proportion of cells from each origin (cortex, hippocampus or La Manno) of the integrated dataset, in reference per cell type. The bottom part represents in grey the overall proportion of the cell type in the integrated dataset.

**(G-H)** UMAP embedding of the integrated E10-P0 cortical and hippocampal single-cell reference dataset. The UMAP **(G)** illustrates the temporal distribution of the cells from early embryonic to postnatal stages, with the stages colour coded as indicated in the legend. Trajectory prediction **(H)** from monocle3 (k=10), with the cell colour representing the pseudotime as projected by monocle3 and indicated in the legend (early - violet, late - yellow).

### Figure S7

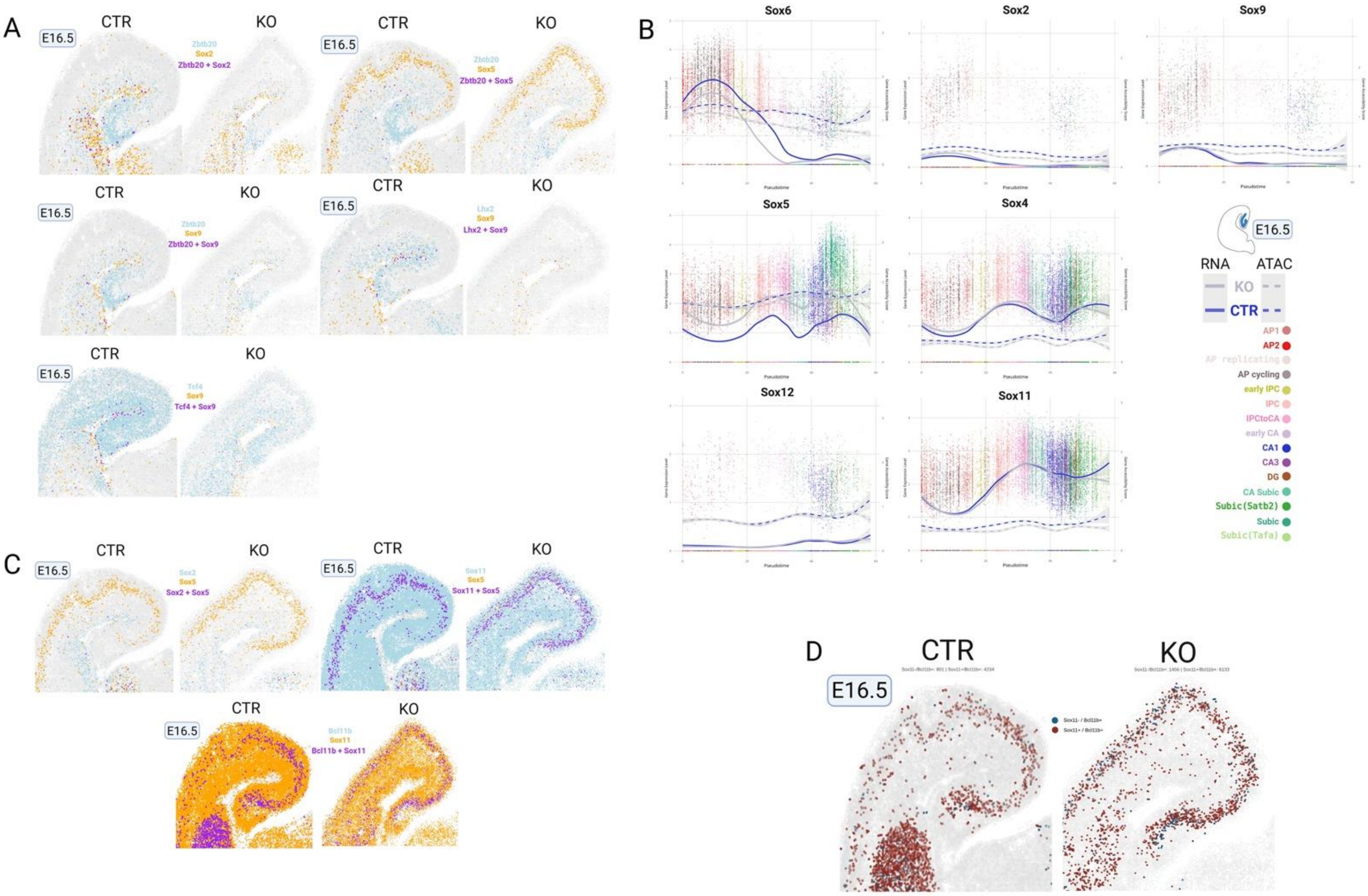



**Figure S7. Expression of and GRNs depending on Sox family members and DOT1L-dependencies**

**(A)** Spatial representation in E16.5 sc-spatial RNAseq showing expression of target genes within the same or different cells. Cells are coloured by RNA expression (normalised expression ≥ 1) and shown for *Zbtb20* (blue) with *Sox2* (orange) [top row, first column], *Sox5* (orange) [top row, second column], or *Sox9* (orange) [second row, first column]; for *Lhx2* (blue) with *Sox9* (orange) [second row, second column]; for *Tcf4* (blue) with *Sox9* (orange) [third row, first column], with cells co-expressing both markers highlighted in purple in CTR (left) and KO (right).

**(B)** Pseudotime expression and accessibility plots for SOX member present in the dataset along the hippocampal (E16.5, monocle K=10) differentiation pseudotime axis in CTR (blue lines) and KO (grey lines). Individual cell data points are colour-coded by cluster identity and are positioned according to their expression (left y-axis) while accessibility is shown on right y-axis. Solid lines represent smoothed expression along the trajectory, dashed lines smoothed accessibility along the trajectory.

**(C)** Spatial representation at E16.5 in sc-spatial RNAseq showing expression of target genes within the same or different cells. Cells are coloured by RNA expression (normalised expression ≥ 1) and shown for *Sox2* (blue) with *Sox5* (orange) [first row, first column]; for *Sox11* (blue) with *Sox5* (orange) [first row, second column]; for *Bcl11b* (blue) with *Sox11* (orange) [second row], with cells co-expressing both markers highlighted in purple in CTR (left) and KO (right).

**(D)** Spatial representation at E16.5 showing gene distribution between the *Bcl11b+/Sox11+* fraction in red, and the *Bcl11b+* (*Sox11*-negative) fraction in blue. Cells are colour-coded by RNA expression (normalised expression ≥ 1) in control (left) and cKO (right).

### Supplementary table 1: Chip-qPCR primers

| gene | mm10 coordinate | primer | site |
| --- | --- | --- | --- |
| Lhx2 | chr2:38333295-38334236 | GCCCTTTGTCATAAGCCCTCT | S1 |
| | | AGTAACATGACTCTGGCAGCC | |
| Lhx2 | chr2:38347664-38348552 | ACATTTGCTACCCACACTCGT | S2 |
| | | GGTAAAATTGTGACGTGGCCA | |
| Tcf4 | chr18:69570716-69571592 | GTCCCCTTTCAAAGAGCAGGA | |
| | | GGAGAACACCATCATTCCCGT | |
| Zbtb20 | chr16:43502860-43503775 | TTCGGCATCTGACTGTACCTG | |
| | | GGGGTTTGTGTGTCATGTGTG | |
| Neg ctr | chr4:82505057-82506269 | GGCCCTGGTTTCTAAAGTCCA | |
| | | TCCTGAACTGTAACCCTGGGA | |

### Supplementary table 2: Antibodies used for Immunostainings

| Gene | Company | Catalog Number |
| --- | --- | --- |
| Satb2 | Abcam | ab92446 |
| Tbr1 | Abcam | ab183032 |
| Sox2 | Cell Signaling | #23064S |
| Tcf4 | Proteintech | 22337-1-AP |
| Pax6 | AbD Serotec | ab39973 |
| Tbr2 (Eomes) | Millipore | AB2283 |
| Prox1 | Biolegend | 925201 |
| SOX11 | Millipore | ABN105 |
| Ctip2 (Bcl11b) | Abcam | ab18465 |
| LHX2 | Bethyl | A302-198A |
| ZBTB20 | Sigma | HPA016815 |

### Supplementary table 3: Probes used for smFISH

| Probe | Catalog number | Fluorophore Dilution |
| --- | --- | --- |
| RNAscope® Probe- Mm-Cpne4-C3 | 474721-C1 | 1:1000 |
| RNAscope® Probe- Mm-Grp-C3 | 1079131-C3 | 1:1000 |
| RNAscope® Probe- Mm-Grik4-C2 | 442021-C2 | 1:800 |
